# Activation of the Human Sweet Taste Receptor by a Sweet Protein

**DOI:** 10.64898/2026.12.02.770574

**Authors:** Zhengyuan Lu, Zhang Juen, Andrew N. Chang, Jakub N. Kubina, Anthony W.P. Fitzpatrick, Charles S. Zuker

**Affiliations:** Zuckerman Mind Brain Behavior Institute and Department of Biochemistry and Molecular Biophysics, Vagelos College of Physicians and Surgeons Columbia University, New York, NY, USA; Howard Hughes Medical Institute, Vagelos College of Physicians and Surgeons, Columbia University, New York, NY 10032, USA; Department of Biological Sciences, Columbia University, New York, NY, USA; Department of Neuroscience, Vagelos College of Physicians and Surgeons, Columbia University, New York, NY 10032, USA

## Abstract

The cryo-EM structure of the human sweet taste receptor bound to artificial sweeteners but lacking the associated G protein, was recently reported ^1–3^. Here, we resolve the receptor in its complete ligand- and G protein-bound complex. Our results delineate the structural transitions spanning the resting apo state to the fully engaged ternary complex, revealing extensive, receptor-wide rearrangements. We next define the structural basis for the activity of the natural sweet-tasting protein thaumatin. We show that thaumatin acts on the sweet receptor to drive closure of the orthosteric binding pocket even in the absence of a bound ligand, effectively mimicking ligand occupancy from a distance, and promote the topological reorganization of the 7TM helices required for G protein coupling and receptor activation. Our findings reveal how a sweet protein allosterically hijacks the receptor’s activation mechanism, and establish a framework for the rational design of sweet-tasting polypeptides and allosteric modulators of the human sweet taste receptor.

## INTRODUCTION

Few sensory experiences are as immediately recognizable, or as widely shared across human cultures, as the perception of sweetness. In humans, the sweet receptor responds to a broad range of compounds, including natural sugars and artificial sweeteners with a diversity of structures and affinities ^4–6^. Notably, it also responds to a variety of sweet proteins ranging from ∼50 to over 200 amino acids in length, and with relative potencies spanning ∼100x to thousands of times that of sucrose ^6–10^. One of the sweetest is thaumatin, a 22 kDa protein sourced from the plant *Thaumatococcus daniellii* ^8^. Understanding how the human receptor is activated by artificial sweeteners and by sweet proteins can provide great insights into the biology of taste receptor function, and uncover entirely new strategies that can be exploited to modulate these GPCRs.

The sweet taste receptor is an obligate heterodimer composed of the TAS1R2 and TAS1R3 subunits ^4,11,12^. These subunits belong to the class C family of G protein–coupled receptors (GPCRs), a group that also includes metabotropic glutamate receptors (mGluRs) ^13–16^, calcium-sensing receptors (CaSR) ^17,18^, and GABAb receptors ^14,19–21^. Members of this family are distinguished by a conserved modular architecture: A large extracellular Venus flytrap (VFT) domain that contains the orthosteric ligand-binding site and undergoes ligand-induced closure, a cysteine-rich (CR) domain that acts as a linker transmitting conformational changes, and a canonical seven-transmembrane (7TM) domain embedded in the membrane that mediates the coupling to the intracellular G protein ^13,14^. Coordinated conformational changes across these domains enable signal transduction from extracellular ligand binding to intracellular signaling ^22^.

Recently, we^1^ and others^2,3^ determined the structure of the human sweet receptor bound to different artificial sweeteners in the absence of the G protein. Here, we used single-particle cryo-electron microscopy (cryo-EM) to determine the structure of the human receptor bound to the artificial sweetener neotame plus the heterotrimeric G-protein. We characterize its changes from the apo state, to a ligand-bound state with no G-protein, to the activated state including ligand and G-protein.

To elucidate the structural basis for the activation of the human receptor by a sweet protein, we solved its structure bound to thaumatin, the largest characterized sweet protein ^8^. Our results reveal a plant-derived mechanism that commandeers the sweet taste receptor to enhance fruit consumption and facilitate seed dispersal. We describe the extensive conformational rearrangements of the receptor upon activation by a sweet protein and G protein engagement, encompassing the VFT domains, CR linkers, and transmembrane helices.

## RESULTS

A hallmark of the activation of class C GPCR is the pronounced reorientation of the 7TM domains, with large-scale inter-subunit displacements ^23–26^. This stands in contrast to recent reports suggesting that sweetener-evoked activation of the sweet receptor from the apo state involves only minimal topological changes in the CR-linkers and TM domains ^2,3^. Notably, these apo to sweetener-bound structural comparisons were carried out in the absence of G protein. We reasoned that ligand-binding to the receptor in the absence of the G-protein may produce receptors that fail to adopt or stabilize a fully active conformation, instead remaining in a state where the CR-linker and 7-TMs still resemble the apo form.

First, we set out to determine the cryo-EM structure of the sweet receptor in its apo state, ensuring it cannot be activated even in the presence of sugars during cell expression. We expressed and purified the human sweet receptor with a single mutation in the ligand binding pocket (residue D142A in TAS1R2, Figure S1)^1^ this mutation is sufficient to eliminate receptor binding to glucose (Figure S1C), an essential component of the cell culture medium.

We solved the cryo-EM structure of the apo state of the TAS1R2+3 heterodimer at an average resolution of 3.57 Å (Figure S1E). We then refined the VFT plus upper half of the CR-linkers (VFT-CR) and the lower CR linkers plus the TM domains (CR-TM) to a resolution of 3.30 Å and 4.34 Å, respectively (Figures S1E, S2). As expected for a sweet receptor in the absence of ligand binding, both TAS1R2 and TAS1R3 VFTs are in the open conformation (Figure S3), a common feature of the Apo state class C GPCR ^23,27,28^. This apo structure is fully superimposable with recent reports of the sweet receptor in the apo state ^2,3^ (Figure S2D).

### A Receptor-ligand-G protein complex

In our earlier efforts to solve the structure of the human sweet receptor heterodimer bound to the artificial sweeteners sucralose or aspartame together with the G protein (a miniGs/gust fused via a 20-amino-acid flexible linker to the C-terminus of TAS1R3), most particles showed no resolvable G protein, and fewer than 10% contained only a poorly resolved G protein associated with TAS1R2 ^1^. We hypothesized that our inability to obtain high-quality particles representing the full complex, namely the heteromeric receptor with ligand occupying the orthosteric pocket and the Gαβγ heterotrimer bound to TAS1R2, may be due to the low affinity of the sweetener ligands (sucralose ∼45 µM, aspartame ∼200 µM; Figure S4A), likely resulting in suboptimal occupancy rates, thus preventing the formation of a stable ternary complex.

Our strategy was to use neotame, an artificial sweetener approximately 10,000x sweeter than sugar, and over 10x sweeter than sucralose and aspartame in human taste tests ^6,29,30^. Indeed, using cell-based assays we measured the EC_50_ of neotame for the human sweet taste receptor at 2 µM (Figure S4A). For structural determination, we used a dual expression construct containing an HA tagged TAS1R2, a FLAG tagged TAS1R3 and a miniGs/gust fused to the C-terminus of TAS1R3 by a 20 amino acid flexible linker; the tissue culture cells used for receptor purification also co-expressed the G protein beta and gamma subunits (Figure S4B). Under these conditions, the majority of the particles now contained the full-length heteromeric sweet receptors in complex with neotame and a well-resolved heterotrimeric G protein (Figure S4C), allowing us to reconstruct a consensus map for the full complex at a resolution of 3.82 Å (Figure S4D). Further local refinement produced density maps for the VFT-CR, CR-TM and the G protein at a resolution of 3.66 Å, 3.94 Å and 3.31 Å, respectively (Figures S4D, S5). The cryo-EM maps enabled us to build models with side chains (Figure 1A-B), except for a few disordered sections that included the extracellular loops (residues 343-357 in TAS1R2, residues 47-53, 247-254 and 355-367 in TAS1R3), and a few amino acids in the C terminus (residues 830-839 in TAS1R2 and 823-852 in TAS1R3; Figure S5D).

**Figure 1.**
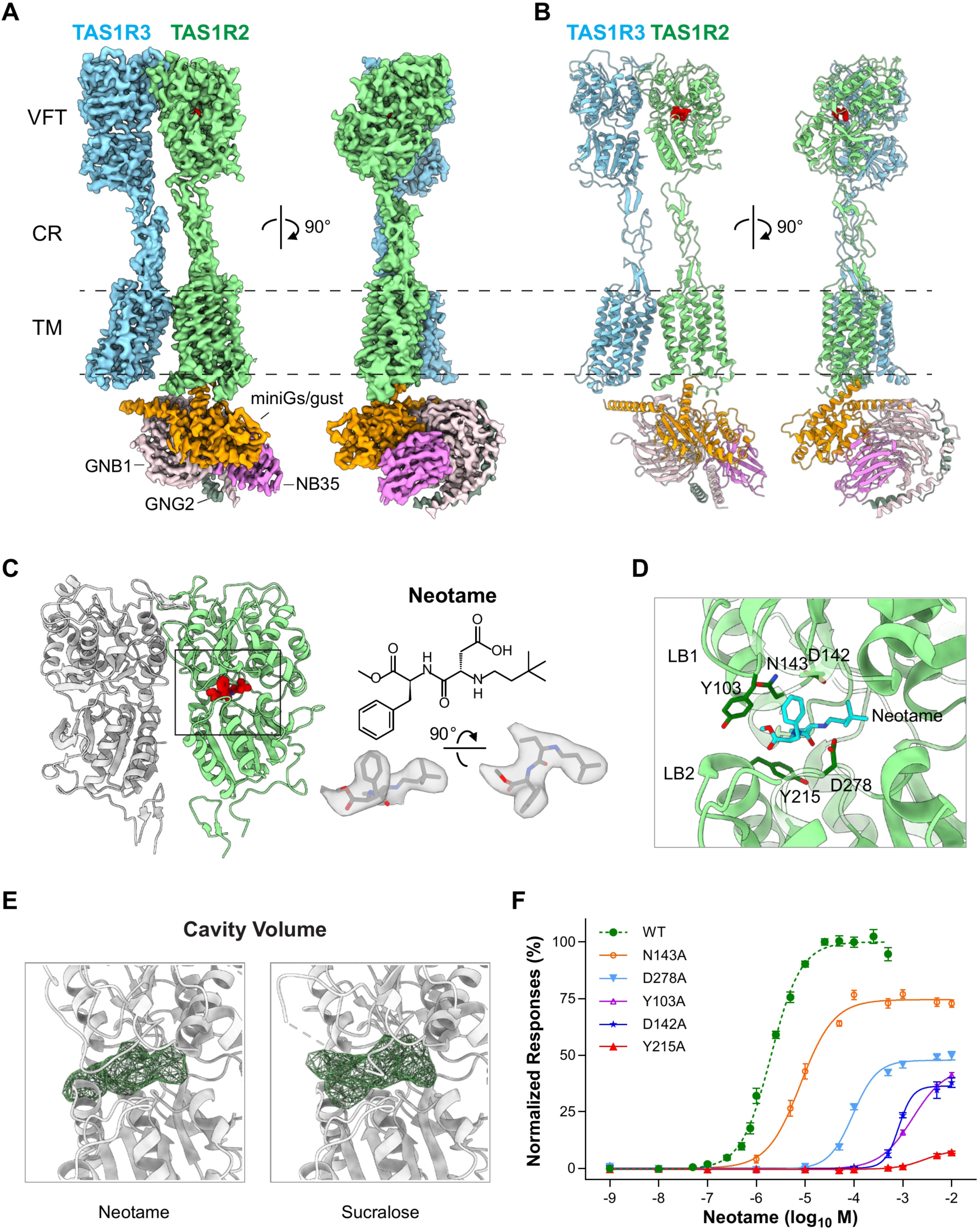
Structure of the neotame + G protein-bound human sweet receptor. (A and B) Cryo-EM composite density map (A) and atomic model (B) of the neotame- plus G protein-bound human sweet receptor. The neotame molecule is colored red. Two views of the receptor maps and models are presented, related by a 90° rotation. Green, TAS1R2; blue, TAS1R3. The G protein components (miniGs/gust, GNB1, GNG2) and the nanobody Nb35 are labeled; the VFT, CR, and TM domains are indicated, and the dashed lines mark the boundaries of the lipid bilayer. (C) Left, model of the neotame-bound TAS1R2 VFT. Green, TAS1R2-VFT; grey, TAS1R3-VFT. The neotame molecule is highlighted in red. Right, neotame modeled within the ligand cryo-EM density; the chemical structure of neotame is also displayed. (D) Close-up view of neotame-bound TAS1R2 binding pocket. Five residues (Y103, D142, N143, Y215 and D278) in close proximity to the neotame molecule, and selected for site-directed mutagenesis are depicted as stick models. The neotame molecule is displayed in cyan. (E) Binding pocket cavities in neotame vs sucralose-bound TAS1R2 are shown in green mesh. Volume = 1031.4 Å^3^ (neotame) vs 1379.6 Å^3^ (sucralose), calculated using Fpocket (see STAR methods). (F) Neotame dose responses of WT and mutant receptors (TAS1R2-Y103A, D142A, N143A, Y215A and D278A) in cell-based calcium imaging assays. Flp-In 293 cells (Invitrogen, R75007) stably expressing Gα15/gust44 ^39^ and jGCaMP7s ^40^ were transduced with baculoviruses encoding WT or mutant receptors. Responses were corrected by subtracting corresponding responses from cells transduced with empty vectors (see STAR Methods). Data are mean ± SEM; n = 8–9 independent replicates. Data are shared with Figure 4C. WT data are also shared with Figures S4A and S9C. See also below for comparisons with sucralose and thaumatin.

### Binding of Neotame

To achieve the best possible resolution for the binding pocket and neotame docking, we applied local refinement and 3D variability analysis to the VFTs, and obtained a high-quality density map at a resolution of 3.39 Å (Figure S4D, Figure S5). Similar to our results with sucralose-bound sweet receptors ^1^, we observed a strong electron density in between lobes LB1 and LB2 of the TAS1R2-VFT, allowing us to unambiguously model the binding of neotame to the human sweet receptor (Figure 1C). Next, we compared the TAS1R2 ligand-binding pocket in the neotame-bound state versus sucralose-bound receptors. As anticipated, neotame binds to the TAS1R2 subunit in the same orthosteric binding site as sucralose ^1^. Importantly, there are notable differences in the state of the VFT-sweetener interactions. Although the VFT is closed in both cases, neotame makes significantly more contacts (Figure S6A); this is further illustrated when comparing the volume of the binding pocket between the much higher affinity neotame versus sucralose (Figure 1E). We suggest that this enhanced clamped-state greatly increases ligand occupancy and reduces variability, thus allowing the capture of such a large fraction of particles in the active state coupled to the G-protein (∼80% vs ∼10% in the neotame versus sucralose^1^ receptor complexes). In addition, neotame binding stabilizes the previously disordered loop at residues 43–58 in the TAS1R2 VFT, enabling its modeling (Figure S5).

To substantiate the molecular interactions between neotame and the sweet receptor, we examined site-directed mutants of TAS1R2 residues located in proximity to the observed neotame density (Figure 1D). The Y215A, Y103A, D142A, D278A, and N143A mutants each significantly impaired the receptor’s response to neotame, shifting the EC50 by ∼1000-, 800-, 400-, 40, and 4-fold, respectively (Figure 1F). For comparison, the Y215A, Y103A, D142A, D278A, and N143A mutants shifted the EC50 for sucralose by ∼250-, 160-, 90-, 200, and 1.5-fold, respectively^1^. This is consistent with the structural models (Figure 1D), and further highlights how different sweeteners are distinctly accommodated within the binding pocket (see section below on thaumatin binding for additional mutants).

### Rearrangement of CR and TM domains upon G protein engagement

Our density maps enabled unambiguous placement of all 14 TM helices in the heteromeric receptor (Figure 1, Figure S5B,D). As hypothesized, the CR and TM domains of the neotame-bound, G protein–engaged receptor now reveal pronounced structural rearrangements compared to both the apo state and ligand-bound receptors lacking G-protein engagement ^1–3^. Indeed, the CR–TM domains transition to a ‘parallel’ conformation (Figure 2A), with the two CR domains now splayed apart ∼ 20 Å. For the transmembrane helices, the ligand-bound TAS1R2 subunit undergoes an approximately 130° rotation (Figure 2B-C), reconfiguring the subunit interface from a TM6–TM6 in the apo state to a TM4–TM4 arrangement (Figure 2C; see Figure 2D for an illustration of the rotation). In this process, the TM6 helices separate from ∼6 Å to ∼45 Å, while the TM4 helices reorient from a separation of ∼50 Å in the apo state to only ∼6 Å in the liganded and G-protein bound complex, becoming the closest points between the helices of the two subunits. The extent of this rearrangement mirrors the large-scale topological changes reported for other class C GPCRs, where activation similarly involves coordinated reorientation of the CR and TM domains ^23–26^.

**Figure 2.**
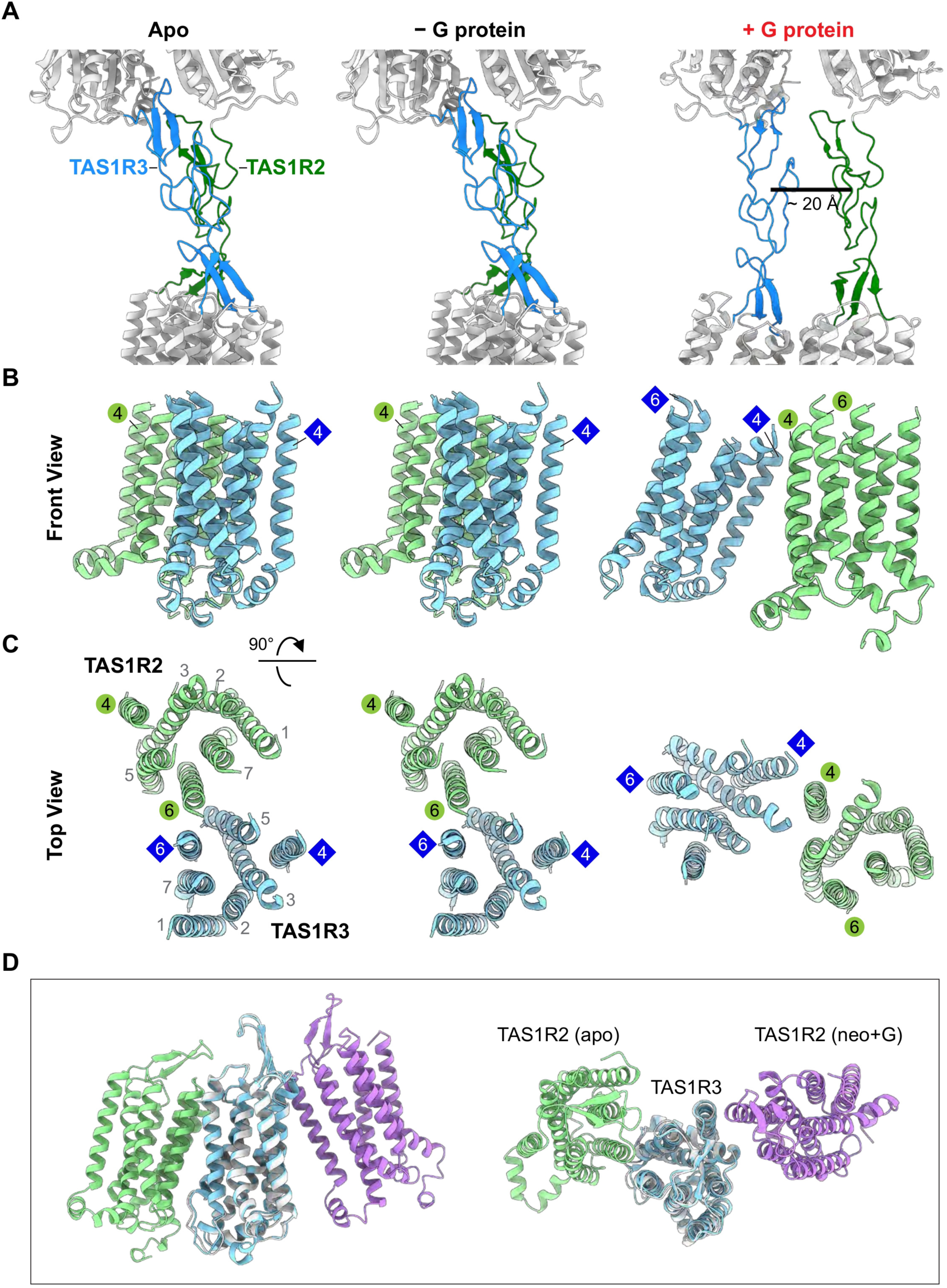
CR and TM domains in neotame + G protein-bound receptor. (A) Front view of human sweet receptor in apo (left), sucralose-bound (no G protein, PDB: 9NOT, middle) ^1^, and neotame + G protein-bound (right) states. TAS1R2-CR is highlighted in green and TAS1R3-CR in blue. The black line denotes the distance (∼20 Å) between the center of two CR linkers in neotame + G protein-bound receptor. The remainder of the receptor is shown in gray. (B) Front view of the sweet receptor TM domains across the three states. Models are shown in the same view as panel A. TAS1R2, green; TAS1R3, blue. The circled (TAS1R2) and diamond (TAS1R3) markers highlight helices TM4 and TM6, whose inter-subunit orientations are depicted in panel (C) below. (C) Top view of the TM domains of the sweet receptor in the three states, illustrating the relative positions of the TM helices. Models are 90° rotated relative to panel B. Numerical labels denote helices TM1–TM7. See text for the distances between TM4 and TM6 helices in the different states of the receptor. (D) Overlay of the TM domains in apo and neotame + G protein-bound states. Shown are front (left) and top views (right). The structures are aligned based on TAS1R3 TM, illustrating the rotation of the TAS1R2 TM domain to go from apo to the neotame + G protein-bound state. Green, apo TAS1R2; blue, apo TAS1R3; violet, neotame+G TAS1R2; grey, neotame+G TAS1R3.

Lastly, we asked whether G-protein engagement is indeed essential to stabilize the large-scale rearrangement of the TM helices, even for a high affinity ligand such as neotame. Therefore, we solved the structure of the neotame-bound receptor in the absence of G-protein. As predicted, while the VFTs show the anticipated neotame bound to the TAS1R2 VFT, the CR linker and TM domains remain in an apo-like state (Figure S6B), further substantiating why previous studies comparing apo and ligand-bound receptors failed to observe the large-scale structural transformations in the TMs common to the active state of family C receptors ^14,31^. Taken together, these new structures delineate the receptor’s conformational trajectory from the basal apo state, through a ligand-bound but G protein–uncoupled form, to a fully engaged ternary complex comprising both ligand and G protein (Figure S6C).

### Structure of the human sweet receptor activated by a sweet protein

Thaumatin is a naturally occurring 22 kDa intensely sweet protein extracted from the fruit of the West African perennial herb *Thaumatococcus daniellii*. In human taste tests, it is perceived as being >100,000x sweeter than sugar on a molar basis ^8^.

Thaumatin is too large to enter the orthosteric pocket, and a number of models have been proposed for its binding to the sweet receptor ^32–35^. We reasoned that elucidating the structural basis of its interaction with TAS1R2+3 may provide important insights into different mechanisms of receptor activation, and inform strategies to engineer sweet proteins with tailored properties.

We purified heteromeric receptors plus G-protein in the presence of thaumatin (Figure S7A). As observed even in the 2D views, there is substantial asymmetry between the two subunits with a large density bound to the receptor (Figure S7B).

Our structural analysis revealed two main conformations for the receptor-thaumatin-G protein complexes (Figure 3, Figure S7C, Figure S8). For conformation 1, we determined the cryo-EM structure at an average resolution of 4.44Å for the consensus map. Further refinements produced a composite map with a resolution of 3.57 Å for the thaumatin bound extracellular domains (ECD=VFT+CR), and a resolution of 4.31 Å for the TM domains and 4.77 Å for the G protein. For conformation 2, we obtained a consensus map at an average resolution of 3.77 Å, and a composite map with a resolution of 3.46 Å for the thaumatin-bound ECD, 4.97 Å for the TM domains, and 4.32 Å for the G protein, respectively.

**Figure 3.**
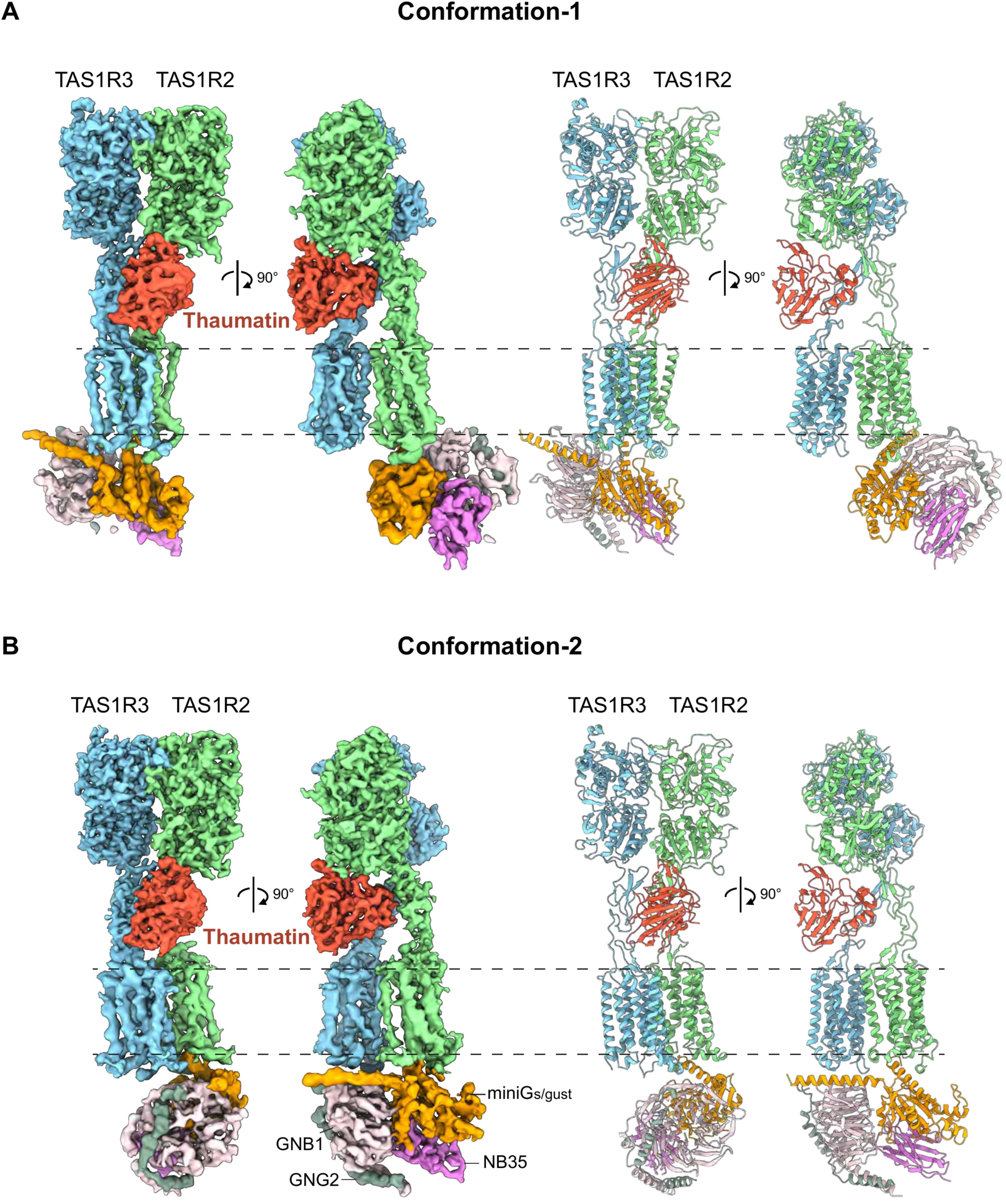
Structures of the thaumatin- and G protein-bound human sweet receptor. (A) Cryo-EM composite map (left) and model (right) of the thaumatin + G protein-bound TAS1R2+3 in conformation 1. For both the map and the model, two views related by a 90° rotation are shown. Green, TAS1R2; blue, TAS1R3; red, thaumatin. The G protein complex is shown at the bottom, and the dashed lines mark the lipid bilayer. (B) Cryo-EM composite map (left) and model (right) of the thaumatin + G protein-bound TAS1R2+3 in conformation 2. The G protein components (miniGs/gust, GNB1, GNG2) and the stabilizing nanobody Nb35 are labeled. Colors, and the two views related by a 90° rotation, are as in (A).

The two conformations are nearly identical in the VFTs and CRs (Figure S9A, RMSD=1.27 Å), but differ in the orientation of the TM domains (Figure 3, see below). To achieve the best possible structure for the thaumatin-bound ECD, we applied local refinement to particles from both conformations, producing a high-quality density map at a resolution of 3.14 Å (Figure S7C,D).

### Thaumatin mimics the effect of ligand binding

One of the most unexpected features of the full complex structure, comprising TAS1R2, TAS1R3, thaumatin and G-protein, is the thaumatin-evoked closure of the orthosteric binding site in the TAS1R2 VFT, far from the thaumatin-binding interface. Indeed, the action-at-a-distance exerted by thaumatin on the VFTs strongly suggests that clamping of the ligand-binding site is critical for effective receptor activation. Figure 4 compares the VFTs in the neotame-bound receptor versus thaumatin, highlighting the overall similarity in their structures.

**Figure 4.**
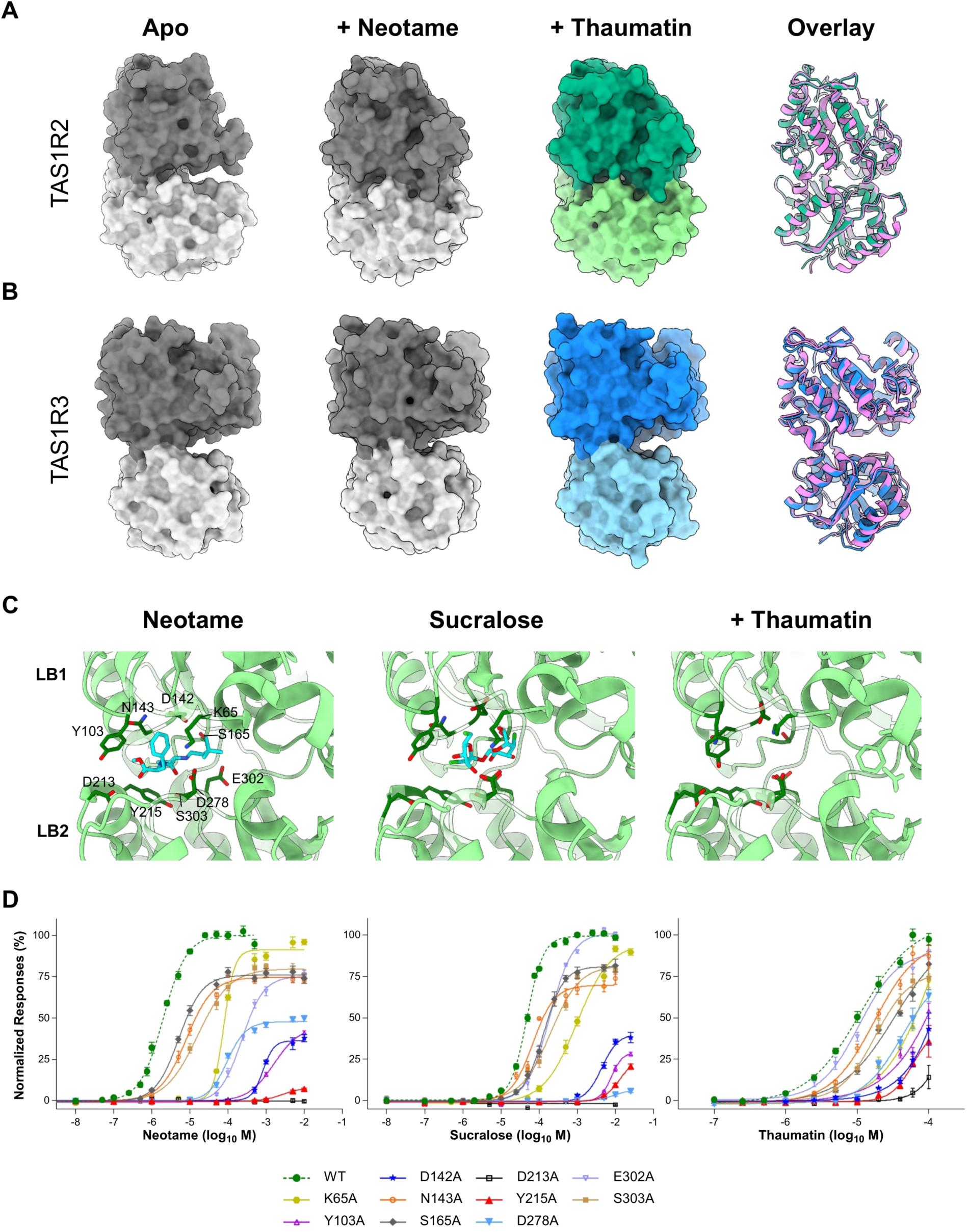
Thaumatin mimics ligand binding. (A) Surface models of TAS1R2 VFT domains in apo, neotame+G protein-bound, and thaumatin+G protein-bound states. In all cases, the binding clefts face the right. The overlay of TASR2 VFT in the neotame (magenta) and thaumatin (green) bound form is shown in ribbon model on the far right; RMSD=1.03 Å for all atoms, 0.44 Å for Cα. In each surface model, the upper (LB1) and lower (LB2) lobes are shown in darker and lighter shades; the apo and neotame-bound VFTs are gray. (B) Surface models of TAS1R3 VFT domains in apo, neotame+G protein-bound, and thaumatin+G protein-bound states. In all cases, the cleft opening faces the right. The overlay of TASR3 VFT in the neotame (magenta) and thaumatin (blue) bound form is shown in ribbon model on the far right; RMSD=1.43 Å for all atoms, 1.01 Å for Cα. (C) Close-up view of TAS1R2 binding pocket in neotame-, sucralose- and thaumatin-bound structures. Ten residues selected for site-directed mutagenesis are depicted as stick models (K65, Y103, D142, N143, S165, D213, Y215, D278, E302 and S303). The neotame and sucralose molecules are displayed in cyan. (D) Dose responses of the ten binding pocket mutants in cell-based assays for neotame, sucralose and thaumatin. Responses were corrected by subtracting corresponding responses from cells transduced with empty vectors (see STAR Methods). Data are mean ± SEM; at least 4 independent replicates. The data for neotame in WT, Y103A, D142A, N143A, Y215A, and D278A receptors are shared with Figure 1F. The WT data are also shared with Figures S4A and S9C. Note that thaumatin’s limited solubility at high concentrations caps our cell-based assays at ∼100 μM.

The availability of a closed flytrap in the absence of ligand affords a unique view into the nature of the VFT: if closing the VFT, rather than filling it, is what is required to activate the receptor, then mutations that destabilize the orthosteric site should have two consequences, they should weaken thaumatin’s ability to form a stable complex, and they should reduce receptor activation. We tested these predictions with complementary functional and structural experiments.

First, we explored the effect of mutations in the orthosteric binding pocket. Our strategy was to examine non-conservative substitutions at 10 sites in the sweetener binding pocket (Figure 4C), and evaluate the mutant receptors in cell-based assays. Our results showed that 7 of the 10 site-directed mutants each significantly impacted responses to thaumatin (based on EC_50_ increases greater than 2-fold, Figure 4D; see STAR methods), substantiating the importance of VFT closure in thaumatin’s action. For direct comparison, the mutant responses to neotame and sucralose are also shown.

Next, we attempted to determine the structure of the D142A mutant receptor in the presence of thaumatin. We chose this binding pocket mutant deliberately, as our earlier work had shown a strong effect on sweetener action ^1^, and that it purifies to yield high-quality particles (Figure S3). However, all resolvable particles showed no bound thaumatin, with the mutant receptors matching the apo state (Figure S10). These results reinforce the central role played by VFT closure, and support the proposal that receptors with a mutant VFT cannot form thaumatin complexes that are stable enough for purification and high-resolution structure determination.

### Rearrangement of receptor domains

For years, the question of how thaumatin activates the sweet receptor has hinged on where it actually binds; models placed it at the CR linkers ^34^ or the VFT domains ^32,33^. Our cryo-EM structure resolves this directly. Thaumatin instead makes simultaneous contacts across three sites (Figure 5), contacting the CR domains of both subunits, and the lower lobe of TAS1R2 VFT. Indeed, the thaumatin-receptor interface buries approximately 1100 Å^2^ of the heteromeric receptor (700 Å^2^ for R2 and 400 Å^2^ for R3) (Figure 3). The interactions are extensive (Figure 5B), encompassing multiple residues in all three sites, all located within 4 Å of thaumatin (see figure legend for details). Our results show that this three-point grip acts as a molecular bridge that tethers the TAS1R2 CR domain to its VFT, dramatically collapsing the distance between them (Figure 6A). We propose that this bridging force draws lobes 1 and 2 of the TAS1R2 VFT together and closes the ligand-binding cleft as required for receptor activation.

**Figure 5.**
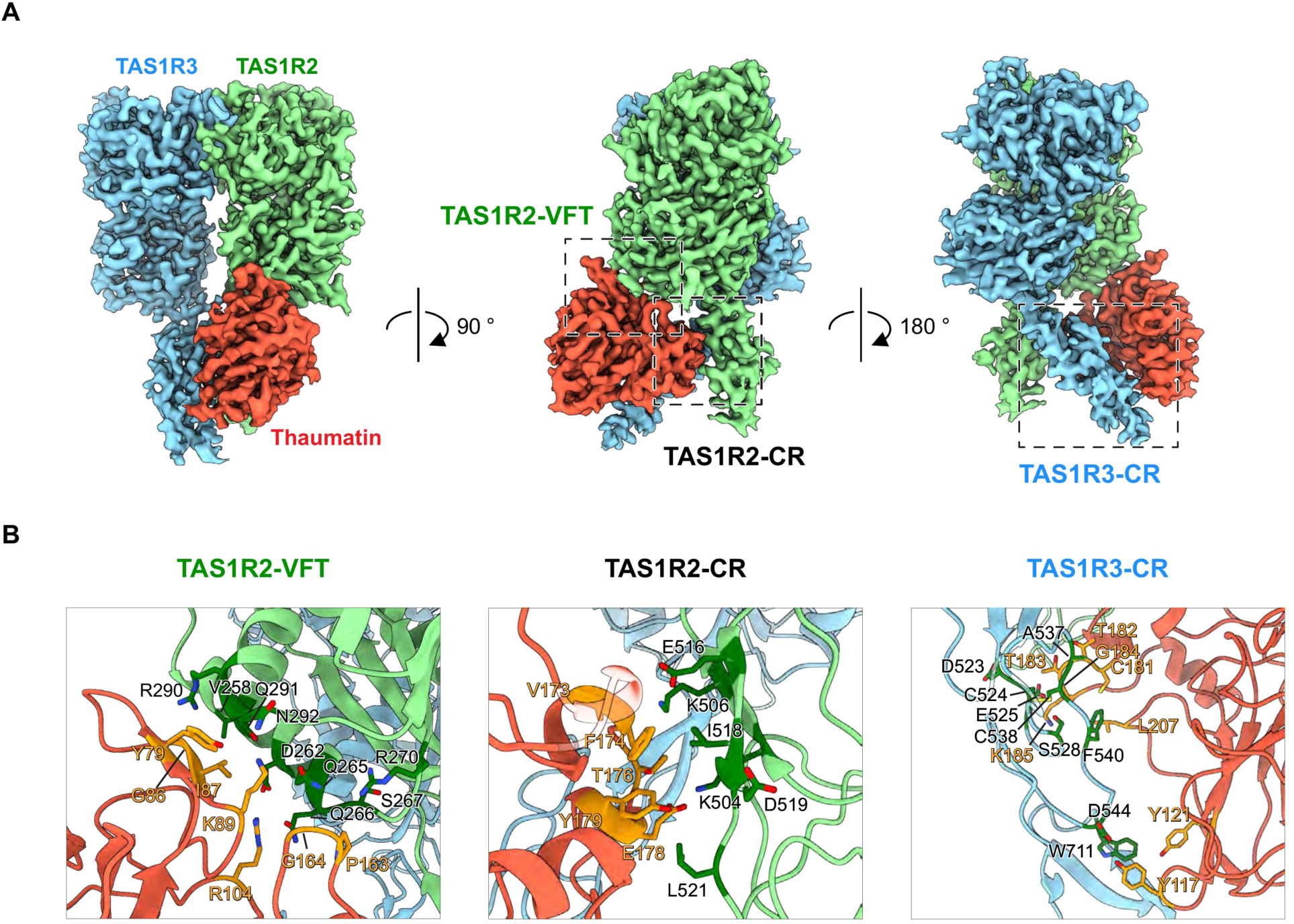
Thaumatin binding to the human sweet receptor. (A) ECD (extracellular domain) of thaumatin-bound human sweet receptor, highlighting three contact sites for thaumatin: TAS1R2-VFT, TAS1R2-CR, and TAS1R3-CR. Green, TAS1R2; blue, TAS1R3; red, thaumatin. Three views are shown, related by 90° and 180° rotations; the dashed boxes indicate the three interfaces shown in close-up in panel (B). (B) Close-up view of the three thaumatin binding interfaces. 24 receptor residues in close proximity (within 4 Å) of thaumatin are depicted as stick models in green. The residues correspond to V258, D262, Q265, Q266, S267, R270, R290, Q291, and N292 in the TAS1R2-VFT; K504, K506, E516, I518, D519, and L521 in the TAS1R2-CR; and D523, C524, E525, S528, A537, C538, F540, D544, and W711 in the TAS1R3-CR. Also shown are 20 thaumatin residues within 4 Å of the receptor, and depicted as stick models in orange. The residues correspond to Y79, G86, I87, K89, R104, P163, and G164 close to the TAS1R2-VFT; V173, F174, T176, E178, and Y179 close to the TAS1R2-CR; and Y117, Y121, C181, T182, T183, G184, K185, and L207 close to the TAS1R3-CR. Note that the thaumatin residues are numbered according to UniProt entry P02883 (signal peptide included).

**Figure 6.**
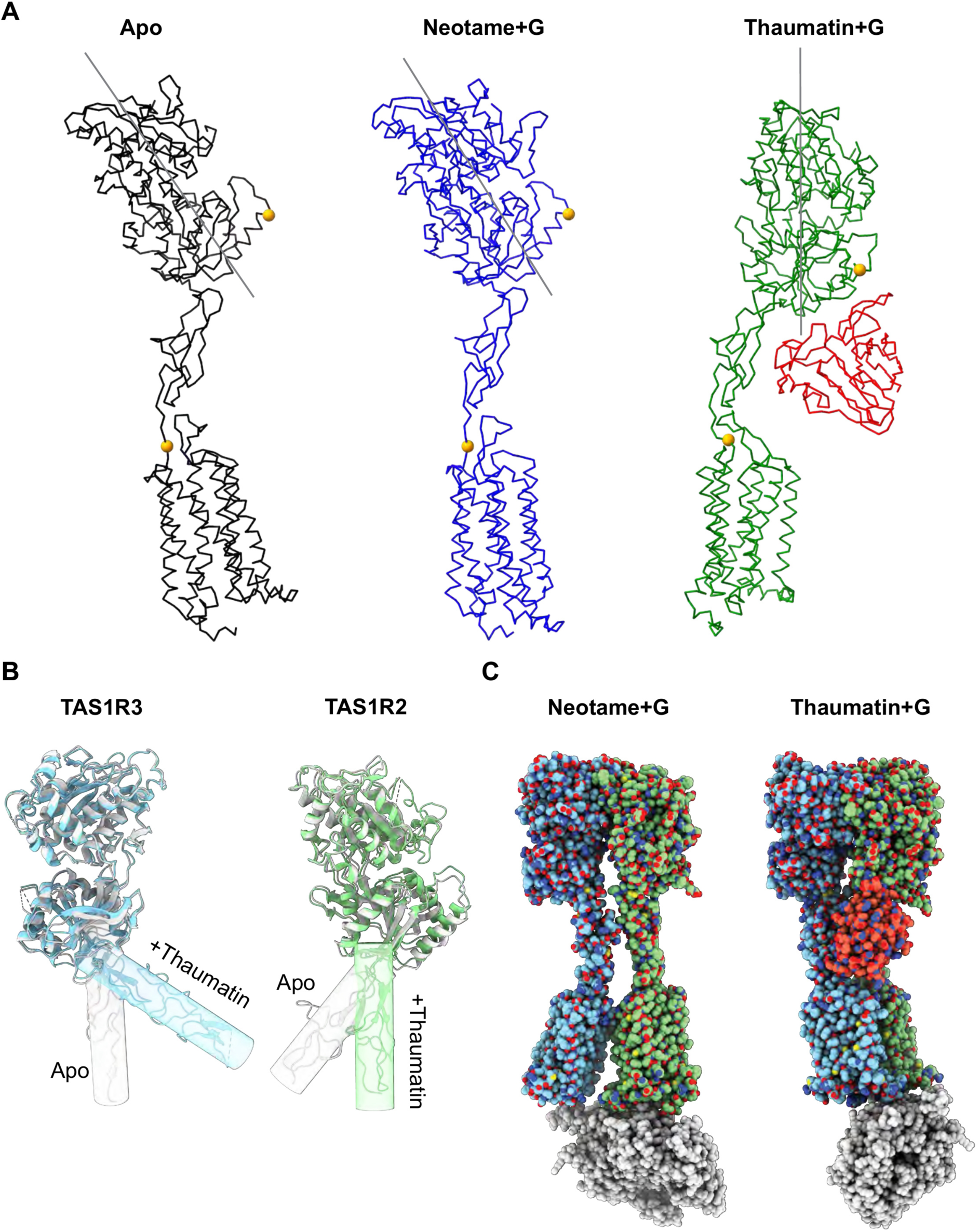
Conformational rearrangement in the thaumatin-bound human sweet receptor. (A) Cα trace models of the TAS1R2 subunit in the apo (black), neotame+G protein (blue), and thaumatin+G protein (green; thaumatin in red; shown is conformation 2); structures are aligned based on the CR domains. The grey lines indicate the orientation of the VFT domains. Orange spheres mark TAS1R2 residues 252 (in VFT) and 557 (in CR); the distances between these two Cα atoms are ∼77 Å (apo), ∼78 Å (neotame+G) and ∼64 Å (thaumatin+G). (B) Comparison of the CR domains in apo (grey) vs. thaumatin-bound TAS1R2 (green) and TAS1R3 (blue). The subunits are aligned on the VFT. The transparent cylinders show CR axes defined by residues 495-554 (TAS1R2) and 499-562 (TAS1R3). The angles measured between the axes are ∼40° for TAS1R2-CR and ∼50° for TAS1R3-CR. (C) Space-filling models of the neotame+G protein and thaumatin+G protein-bound receptors, illustrating the differences in the orientation of CR and TM domains between receptor complexes bound to a sweetener vs the sweet protein. Thaumatin is shown in red and the G protein in gray.

Compared to the apo receptor structure, the CR domains of TAS1R2 and TAS1R3 undergo a rotation of approximately 40° and 50° upon thaumatin binding, respectively (Figure 6B). Interestingly, this CR conformation is also distinct from that of the neotame- plus G protein–bound receptor. Whereas the CR domains adopt a parallel arrangement in the neotame-bound state, the thaumatin-bound CRs are significantly reoriented (Figure 6C), further highlighting the unique conformational changes induced by thaumatin.

Next, we sought to generate receptor mutations that selectively impact thaumatin interactions. We chose 8 different changes based on proximity to the thaumatin interface (see Figure 5B). However, the vast majority of the mutations also impacted responses to neotame (Figure S9C; see legend for details). This indicates that these residues are important for receptor activation by sweeteners and thaumatin, underscoring the contribution of these receptor sites for activation by both classes of molecules. In the future, it will be valuable to further probe the role of the specific thaumatin-receptor interactions; this may require complementing the studies with targeted mutagenesis on the thaumatin molecule itself ^36^.

### Reorganization of TMs

Beyond the extracellular rearrangements, thaumatin binding is accompanied by substantial conformational changes that propagate into the transmembrane domains, consistent with the mechanism by which class C GPCRs relay activation signals across their multi-domain architecture. Within the TM region, the thaumatin-bound receptor adopts a TM5/6–TM6 interface in conformation 1 and a TM3–TM6 arrangement in conformation 2 (Figure 7A-D).

**Figure 7.**
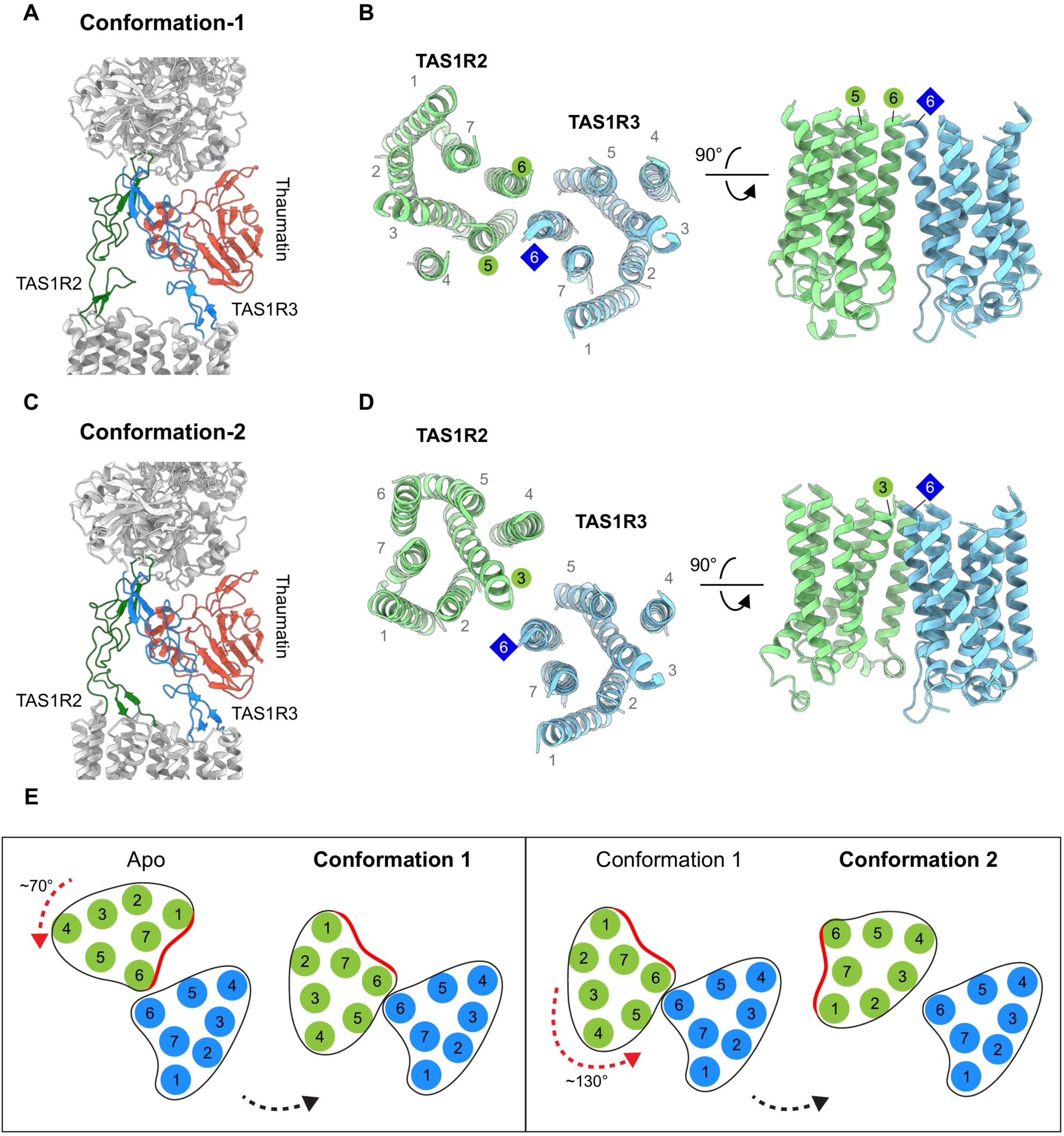
TM conformations of the thaumatin-bound sweet receptor. (A) Side view of the human sweet receptor bound to thaumatin, in conformation 1. TAS1R2, green; TAS1R3, blue; thaumatin, red; the rest of the complex is gray. (B) Top view and front view of the TM domains of conformation 1, showing the relative positions of the TM helices. Numerical labels denote helices TM1–TM7; note the closest interface helices are TAS1R2 TM5/6 and TAS1R3 TM6. The top and front views are related by a 90° rotation; TAS1R2 is green and TAS1R3 is blue. (C) Side view of the human sweet receptor bound to thaumatin, in conformation 2. Colors as in (A). (D) Top view and front view of the TM domains of conformation 2. The closest interface helices are TAS1R2 TM3 and TAS1R3 TM6. The top and front views are related by a 90° rotation; colors as in (B). (E) Cartoons depicting the TM rearrangements from Apo to conformation 1, and from conformation 1 to conformation 2. Green and blue circles denote the TAS1R2 and TAS1R3 TM helices (TM1–TM7), respectively. The red arrows indicate the rotation of the TAS1R2 TM bundle relative to TAS1R3 (∼70° from apo to conformation 1, and ∼130° from conformation 1 to conformation 2). The red highlights were placed to make it easier to compare and follow the rotation of the TM bundles.

To help understand the relationship between the two receptor-thaumatin conformations, which share nearly identical VFT and CR structures, but differ in their TM-G protein conformations, we purified and determined the structure of the sweet receptor bound to thaumatin in the absence of G protein. The ECDs of the thaumatin-bound particles were well resolved (Figure S11), with VFT and CR domains closely matching those of the G-protein–bound structures (Figure S11B-C). The TM domains, however, were highly dynamic and unresolved in most particles. Nevertheless, rigid-body fitting of the subset with the strongest TM density indicated that these G-protein–free complexes resemble conformation 1 rather than conformation 2 (Figure S12A), suggesting that conformation 1 likely represents an intermediate along the G-protein activation pathway ^37,38^, Direct comparison of the two states shows that TAS1R2 rotates ∼130° about its own center in the transition from conformation 1 to conformation 2 (see Figure 7E, Figure S12B).

Together, these studies reveal how a large sweet-tasting protein, despite binding entirely outside the orthosteric VFT pocket, commands the full cascade of activating conformational changes: VFT closure, CR domain rotation, TM domain repacking, and G-protein engagement.

## DISCUSSION

Our structures resolve the ambiguity of how the human sweet taste receptor transitions from the apo state to signaling. Here, we capture three points along the activation trajectory: the ligand-free apo state, a ligand-bound but G protein–uncoupled intermediate, and the fully engaged ternary complex. Our results demonstrate that ligand binding and sweet receptor activation are separable events, and that stabilization of the active state is contingent on G protein engagement rather than on occupancy of the orthosteric pocket alone.

Binding of the high-affinity sweetener neotame in the absence of G protein leaves the CR linkers and TM domains in an essentially apo-like configuration, even as the ligand-binding pocket in TAS1R2 is closed and clamped. This observation reconciles our results with earlier reports that inferred only minimal TM movement upon receptor activation^2,3^, as those comparisons were performed on G protein–free receptors, which are trapped short of the active endpoint. Ligand binding is therefore necessary but not sufficient, it closes the VFT and biases the conformational ensemble, but the G protein is required to stabilize the active TM topology. Indeed, upon G-protein engagement, the CR–TM module transitions from a “cross” to a “parallel” arrangement, and the ligand-bound TAS1R2 subunit rotates swapping the dimer interface from TM6–TM6 to TM4–TM4 packing. This large-scale topological transformation of the transmembrane dimer is dramatic: the TM6 helices, close together in the apo receptor (∼6 Å), splay apart to ∼45 Å, while the TM4 helices collapse from ∼50 Å to ∼6 Å to become the new inter-subunit contact.

If small-molecule sweeteners act from within the VFT, thaumatin shows that the receptor can be driven to an active state from an entirely different site. Too large to enter the orthosteric pocket, thaumatin instead docks against the CR linkers and contacts the VFT of TAS1R2. Its most striking effect is action at a distance: without touching the ligand-binding site, thaumatin induces closure of the TAS1R2 orthosteric pocket, reproducing the closed VFT geometry seen with neotame and other artificial sweeteners ^1–3^. This remote closure, in the absence of a bound ligand, is central for effective receptor activation, as mutations in the orthosteric pocket significantly reduce thaumatin’s ability to activate the receptor. In essence, this sweet protein hijacks the receptor’s own activation logic.

Much like we observed with artificial sweeteners, the G protein also plays an essential role in stabilizing the TM topology of the thaumatin-bound complexes. Here we captured the sweet receptor–sweet protein–G protein complex in two distinct states. Both share the same VFT closure and CR-domain rearrangements, but they differ in their TM domains: in conformation 1, these have undergone approximately a 70° transition from the apo state, whereas in conformation 2 they are substantially further remodeled. Rather than representing independent conformers, these two states may capture sequential steps along the G-protein activation pathway, providing a structural view of thaumatin-driven activation as a stepwise progression through defined intermediates.

Together, our results define fundamentally distinct routes to human sweet-receptor activation: orthosteric clamping by small molecules such as neotame, sucralose, and aspartame, and remote, CR-linker–anchored clamping of the TAS1R2 VFT by a sweet protein. Notably, although both routes lead to G-protein engagement, the structural transitions in the CR- and TM domains differ markedly between them.

Beyond taste biology, our results provide a template for engineering high-potency polypeptide-based allosteric modulators for the human sweet receptor. Because sweet polypeptides are based on natural products, they offer advantages that synthetic sweeteners cannot, they will be largely non-caloric, biodegradable, and build from fundamental constituents of the human diet. Our results establish a structural basis for engineering naturally derived, protein-based sweeteners with tailored potency and selectivity, offering a compelling and sustainable alternative to synthetic compounds.

## MATERIALS AND METHODS

### Expression and purification of the human sweet receptor

The expression and purification methods used in this study were modified from those described in our previous study ^1^.

#### Apo-state human sweet receptor

Human TAS1R2 (UniProt: Q8TE23; residues 20-829; D142A mutation) and TAS1R3 (UniProt: Q7RTX0; residues 21-832, C757R, dbSNP:rs307377) were cloned into a modified pEG BacMam vector ^42^ for co-expression. Proteins were produced in Expi293F GnTI- cells using the Bac-to-Bac expression system (Invitrogen). Sodium butyrate (Thermo Scientific, A11079) was added 8 h post-transduction at a final concentration of 10 mM to enhance expression, and cells were cultured at 30 °C for an additional ∼70 hours. Cells from 1L culture were harvested by centrifugation at 3,200 × g for 15 min and resuspended in 25-30 mL of resuspension buffer (30% PEG400, 50 mM HEPES pH 7.5, 150 mM NaCl and 1/20 tablet protease inhibitor cocktail [Roche, 04693159001]).

Cells were diluted into 100 mL lysis buffer (50 mM HEPES pH7.5, 154 mM NaCl, 10 mM KCl, 0.5 mM MgCl_2_, 0.5 mM CaCl_2_, 1 tablet protease inhibitor cocktail), and lysed by high-pressure homogenization using an EmulsiFlex-C3 (Avestin) at 1,000 bar. Cell debris was removed by two rounds of centrifugation at 11,000× g for 30 min. Membranes were pelleted by ultracentrifugation at 40,000 rpm (Beckman, Type 45 Ti rotor) for 1 h. Membrane proteins were extracted overnight at 4 °C in 75 mL extraction buffer (10% PEG400, 1% lauryl maltose neopentyl glycol (LMNG; Anatrace, NG310), 0.2% cholesteryl hemisuccinate (CHS; Anatrace, CH210), 50 mM HEPES pH7.5, 154 mM NaCl, 10 mM KCl, 0.5 mM MgCl_2_, 0.5 mM CaCl_2_). Insoluble materials were removed by ultracentrifugation at 40,000 rpm (Beckman, Type 45 Ti rotor) for 1 h, followed by filtration through a 0.22 µm PES membrane (Thermo Scientific, 295-4545).

The clarified supernatant was then applied to an anti-FLAG M2 affinity resin (5 mL; Sigma, A2220). The column was washed with 150 mL wash buffer 1 (10% PEG400, 0.05% LMNG, 0.01% CHS, 50 mM HEPES pH 7.5, 154 mM NaCl, 10 mM KCl, 0.5 mM MgCl_2_ and 0.5 mM CaCl_2_), and 75 mL wash buffer 2 (5% PEG400, 0.0075% LMNG, 0.0025% GDN, and 0.002% CHS, 50 mM HEPES pH7.5, 154 mM NaCl, 10 mM KCl, 0.5 mM MgCl_2_ and 0.5 mM CaCl_2_). Bound proteins were eluted with 25 mL wash buffer 2 supplemented with 0.4 mg/mL FLAG peptide (Peptide 2.0). The eluate was concentrated using a 100 kDa MWCO centrifugal filter (Sigma, UFC9100) to ∼0.5 mL and filtered through a 0.2 µm cellulose acetate membrane (GVS, 10467013). The sample was further purified by size exclusion chromatography (SEC) on a Superose 6 Increase 10/300 GL column (Cytiva) equilibrated in SEC buffer (0.005% GDN, and 0.001% CHS, 20 mM HEPES pH7.5, 154 mM NaCl, 10 mM KCl, 0.5 mM MgCl_2_ and 0.5 mM CaCl_2_). Fractions containing monodisperse sweet receptors were pooled and concentrated to ∼1.5 mg/mL using a 100 kDa MWCO centrifugal filter (Sigma, UFC510096).

#### Neotame-bound human sweet receptor

The procedure was identical to that used for the apo-state receptor, with the following modifications: wild-type TAS1R2 (UniProt: Q8TE23; residues 20–829) was used instead of the D142A mutant, and 1 mM neotame was included in all buffers during membrane extraction and all subsequent purification steps.

#### Neotame- and G protein-bound human sweet receptor

Human TAS1R2 (UniProt: Q8TE23; residues 20–829) and TAS1R3 (UniProt: Q7RTX0; residues 21-832, C757R, dbSNP:rs307377) were cloned into a modified pEG BacMam vector for co-expression. An engineered G protein alpha subunit, miniGs/gust ^1^, was connected to the C-terminus of TAS1R3 via a 20-amino acid GS linker.

Expi293F GnTI- cells were co-transduced with baculovirus carrying TAS1R2/TAS1R3 and GNB1/GNG2. Cells from 2 L culture were harvested by centrifugation at 3,200 × g for 15 min and resuspended in 50-60mL resuspension buffer (30% glycerol, 50 mM HEPES pH 7.5, 150 mM NaCl and 1/10 tablet protease inhibitor cocktail (Roche, 04693159001)).

The resuspension buffer was removed by centrifugation at 3,200 × g for 10 min. Cells were then diluted into 170 mL lysis buffer (50 mM HEPES pH7.5, 154 mM NaCl, 10 mM KCl, 0.5 mM MgCl_2_, 0.5 mM CaCl_2_ and 1 tablet of protease inhibitors) and lysed by high-pressure homogenization using an EmulsiFlex-C3 (Avestin) at 1,000 bar. Cell debris was removed by two rounds of centrifugation at 11,000 × g for 30 min. To promote receptor activation and stabilize the G protein complex, the lysate was supplemented with 1 mM neotame (sigma 1070711000), 1.2 mg Nb35 (purified as described previously ^1^) and 7 units of apyrase (NEB M0398L), then incubated at room temperature for 2 h. Membranes were pelleted by ultracentrifugation at 40,000 rpm (Beckman, Type 45 Ti rotor) for 1 h. Membrane proteins were extracted overnight at 4 °C in 140 mL of extraction buffer (5% PEG400, 1% lauryl maltose neopentyl glycol (LMNG; Anatrace, NG310), 0.2% cholesteryl hemisuccinate (CHS; Anatrace, CH210), 50 mM HEPES (pH7.5), 154 mM NaCl, 10 mM KCl, 0.5 mM MgCl_2_, 0.5 mM CaCl_2_, 1 mM neotame, 0.4mg Nb35 and 4 units of apyrase). Insoluble materials were removed by ultracentrifugation at 40,000 rpm (Beckman, Type 45 Ti rotor) for 1 h, followed by filtration through a 0.22 µm PES membrane (Thermo Scientific, 295-4545).

The clarified supernatant was applied to an anti-FLAG M2 affinity resin (5 mL; Sigma, A2220). The column was washed with 150 mL of wash buffer 1 (5% PEG400, 0.05% LMNG, 0.01% CHS, 50 mM HEPES pH7.5, 154 mM NaCl, 10 mM KCl, 0.5 mM MgCl_2_, 0.5 mM CaCl_2_ and 1 mM neotame) and 75 mL of the second wash buffer 2 (2.5% PEG400, 0.0075% LMNG, 0.0025% GDN, and 0.002% CHS, 50 mM HEPES pH7.5, 154 mM NaCl, 10 mM KCl, 0.5 mM MgCl_2_, 0.5 mM CaCl_2_ and 1 mM neotame). Bound proteins were eluted with 25 mL wash buffer 2 supplemented with 0.4 mg/mL FLAG peptide (Peptide 2.0). The eluate was concentrated using a 100 kDa MWCO centrifugal filter (Sigma, UFC9100) to ∼0.5 mL and filtered through a 0.2 µm cellulose acetate membrane (GVS, 10467013). The sample was further purified by SEC on a Superose 6 Increase 10/300 GL column (Cytiva) equilibrated in SEC buffer (0.005% GDN, and 0.001% CHS, 20 mM HEPES pH7.5, 154 mM NaCl, 10 mM KCl, 0.5 mM MgCl_2_, 0.5 mM CaCl_2_ and 1 mM neotame). Monodisperse fractions were pooled and concentrated to ∼3.5 mg/mL using a 100 kDa MWCO centrifugal filter (Sigma, UFC510096).

#### Thaumatin- and G protein-bound human sweet receptor

The procedure was identical to that used for the neotame- and G protein-bound receptor, except that 20 µM thaumatin (TCI, T1144) was substituted for neotame in purification buffers.

#### Thaumatin-bound human sweet receptor

The procedure was identical to that used for the neotame-bound receptor, except that 20 µM thaumatin (TCI, T1144) was substituted for neotame in purification buffers.

#### D142A human sweet receptor in the presence of thaumatin

The procedure was identical to that used for the apo state receptor, except that 20 µM thaumatin (TCI, T1144) was added in purification buffers.

#### Cryo-EM grid preparation and data collection

The procedure was performed as previously described ^1^. Briefly, 3 µL of each sample was applied to a 300-mesh R1.2/1.3 UltrAuFoil grid (Quantifoil) and plunge-frozen using a Vitrobot Mark IV (Thermo Fisher Scientific) with the following settings: 10 s wait time, 0 blot force, 2.5-3.5 s blot time, 100% humidity, and 4 °C. Micrographs were collected on a Titan Krios electron microscope (FEI) at a calibrated pixel size of 0.823 Å, using EPU software (Thermo Fisher). Data were collected at a total dose of 59.06 e^−^/Å^2^ at a dose rate of 16 e^−^ pixel^−1^ s^−1^ over 50 frames (50 ms per frame), with a defocus range of −1.2 to −2.0 µm. A 100 µm objective aperture was used throughout data collection.

### Cryo-EM image processing

The cryo-EM data processing was performed in cryoSPARC ^43^. See also Figures S1, S4, S7 and S11 for the processing workflow.

#### Apo-state sweet receptor (TAS1R2-D142A/TAS1R3)

Cryo-EM movies (n = 48,338) were motion-corrected by patch motion correction module, and contrast transfer functions (CTFs) were calculated using the patch CTF estimation module. The motion-corrected micrographs were curated based on CTF fit resolution, average defocus, and ice thickness (n = 37,808 micrographs were selected). The initial particles (n = 8,483,093) were picked by template picker using a 20 Å lowpass-filtered model, extracted with a box size of 448 pixels (binned by 4), and classified with 2D classification and heterogeneous refinement. The sorted particles (n = 194,392) were re-extracted with a box size of 448 pixels (unbinned) and further classified by 2D classification and heterogenous refinement, resulting in a final particle number of 124,454. The consensus map was reconstructed using the non-uniform refinement module. The VFT-CR and CR-TM were further refined separately by the local refinement module. The final composite map was generated by combining VFT-CR and CR-TM in ChimeraX using volume maximum function.

#### Neotame- and G protein-bound TAS1R2/TAS1R3 complex

Cryo-EM movies (n = 189,043) were motion-corrected by patch motion correction module, and CTFs were calculated using the patch CTF estimation module. Motion-corrected micrographs were curated based on CTF fit resolution, average defocus, and ice thickness, yielding 159,017 micrographs for further processing. Particles (n = 43,197,790) were picked using the template picker with a 20 Å lowpass-filtered model, extracted at a box size of 448 pixels (Fourier cropped to 112 pixels), and subjected to 2D classification and heterogeneous refinement. The sorted particles (n = 796,809) were re-extracted at a box size of 448 pixels and were subjected to heterogenous refinement and 3D variability to yield a working particle stack of 187,575, which was used to individually obtain the highest resolution neotame-bound VFT and the full TAS1R2+3-G protein complex. For the highest resolution neotame-bound VFT, local refinement was first performed using a mask encapsulating the VFT-CR region, then 3D variability was used to isolate particles corresponding to the strongest ligand density. Finally, local refinement was performed on 78,574 particles to yield the highest resolution neotame-bound VFT. For the full TAS1R2+3-G protein complex, local refinement was first performed using a mask encapsulating the CR-TM-G protein region. The particles were then subjected to 3D classification, and the best class (n = 63,592) was used for further analysis. Non-uniform refinement was used to generate the consensus, and 3 local refinements of the VFT-CR, CR-TM, and G protein complex were used to generate the high resolution local refined components of the full TAS1R2+3-G protein complex.

#### Neotame-bound TAS1R2/TAS1R3 complex

Cryo-EM movies (n = 78,406) were motion-corrected by patch motion correction module, and CTFs were calculated using the patch CTF estimation module. Motion-corrected micrographs were curated based on CTF fit resolution, average defocus, and ice thickness, yielding 66,209 micrographs for further processing. Particles (n = 29,816,007) were picked using the template picker with a 20 Å lowpass-filtered model, extracted at a box size of 448 pixels (Fourier cropped to 112 pixels), and subjected to 2D classification and heterogeneous refinement. Selected particles (n = 463,870) were re-extracted at a box size of 448 pixels and further classified by 2D classification and heterogenous refinement, yielding 190,972 particles. The consensus map was reconstructed using the non-uniform refinement module. The VFT-CR and CR-TM were further refined individually using the local refinement module. The composite map was generated by combining VFT-CR and CR-TM maps in ChimeraX using the volume maximum function.

#### Thaumatin- and G protein-bound TAS1R2/TAS1R3 complex

Cryo-EM movies (n = 268,536) were motion-corrected by patch motion correction module, and CTFs were calculated using the patch CTF estimation module. Motion-corrected micrographs were curated based on CTF fit resolution, average defocus, and ice thickness, yielding 235,112 micrographs for further processing. Particles (n = 71,950,079) were picked using the template picker with a 20 Å lowpass-filtered model, extracted at a box size of 448 pixels (Fourier cropped to 112 pixels), and subjected to 2D classification and heterogeneous refinement. Selected particles (n = 1,173,276) were re-extracted at a box size of 512 pixels and further classified by 2D classification and heterogenous refinement, yielding 689,208 particles.

The sorted particles (n = 689,208) were subjected to heterogenous refinement to identify 2 major conformations of the receptor. All subsequent processing was performed independently for conformations 1 and 2. The particles for each conformation were further sorted using heterogenous refinement, and given the weak G protein density, 3D variability analysis was used to isolate particles corresponding to the strongest G protein density, yielding a stack of 63,775 particles for conformation 1 and 61,376 particles for conformation 2. For conformation 1, the final particle stack (n = 63,775) was subjected to non-uniform refinement to generate the consensus, and 3 local refinements of the VFT-CR-thaumatin, CR-TM, and G protein complex were used to generate the locally refined components of the full TAS1R2+3-G protein-Thaumatin complex, conformation 1. For conformation 2, non-uniform refinement (n = 61,376 particles) was used to generate the consensus, and 3 local refinements of the VFT-CR-thaumatin, CR-TM, and G protein complex were used to generate the locally refined components of the full TAS1R2+3-G protein-Thaumatin complex, conformation 2. The composite maps were generated by combining local refined maps in ChimeraX using the volume maximum function.

Separately, given that the VFT-CR-thaumatin domains of both conformations were identical, the working particle stack (n = 689,208) was pooled and locally refined to generate the high resolution VFT-CR-thaumatin map.

#### Thaumatin-bound TAS1R2/TAS1R3 complex

Cryo-EM movies (n = 60,203) were motion-corrected by patch motion correction module, and CTFs were calculated using the patch CTF estimation module. Motion-corrected micrographs were curated based on CTF fit resolution, average defocus, and ice thickness, yielding 54,725 micrographs for further processing. Particles (n = 27,814,145) were picked using the template picker with a 20 Å lowpass-filtered model, extracted at a box size of 448 pixels (Fourier cropped to 112 pixels), and subjected to 2D classification and heterogeneous refinement.

Particles (n = 176,689) showing receptor with thaumatin bound were re-extracted at a box size of 448 pixels and further classified by 2D classification and heterogenous refinement, yielding 104,922 particles. The working stack of 104,922 particles were subjected to local refinement to yield the final VFT-CR-thaumatin map. Separately, this stack was subjected to 3D variability analysis to identify the particles with a resolved T1R2 TM domain. The final stack of 29,860 particles were locally refined around the transmembrane domains to yield the final unsharpened TMD map.

#### TAS1R2-D142A / TAS1R3 receptor in the presence of thaumatin

Cryo-EM movies (n = 139,289) were motion-corrected by patch motion correction module, and CTFs were calculated using the patch CTF estimation module. Motion-corrected micrographs were curated based on CTF fit resolution, average defocus, and ice thickness, yielding 118,430 micrographs for further processing. Particles (n = 38,671,638) were picked using the template picker with a 20 Å lowpass-filtered model, extracted at a box size of 448 pixels (Fourier cropped to 112 pixels), and subjected to 2D classification and heterogeneous refinement. Selected particles (n = 842,458) were re-extracted at a box size of 448 pixels and iteratively classified by 2D classification and heterogenous refinement, yielding a final particle stack of 89,844, which were subjected to non-uniform refinement to yield a consensus map of the D142A mutant in the presence of thaumatin. Then, local refinements were separately performed on the TM-CR and VFT-CR domains to generate the high resolution reconstructions of each half of the receptor.

### Model building

All maps were sharpened using the B-factor automatically calculated in CryoSPARC ^43^. The models of TAS1R2/TAS1R3 (PDB: 9NOR), G protein complex (PDB: 9NOX) and thaumatin (predicted by AlphaFold3 ^44^) were utilized as templates and docked into the cryo-EM maps. The models were iteratively refined using Coot ^45^ and Phenix ^46^ Real Space Refinement. The final refinement was validated using Phenix.

For the neotame- and G protein-bound structure, initial models for building were generated from previously published TAS1R2+3 complex (PDB: 9NOR) and G protein (PDB 9NOX) structures, then rigidly docking fragments into the consensus map. The fragments were then combined and initially refined into the consensus map using CryoNet.refine. After manual inspection and correction of poorly fitting regions, the model was iteratively refined using Coot and Phenix Real Space Refinement. The final refinement was validated using Phenix.

To build the neotame ligand, the crystal structure of neotame was obtained from the Cambridge Crystallographic Data Centre (CCDC) and the electronic Ligand Builder and Optimization Workbench (eLBOW) implemented in Phenix was used to generate geometric restraints. The ligand was rigidly docked into the density map using Phenix Ligand Fit, then refined together with the model of the VFT using Coot and Phenix Real Space Refinement.

### Cell-based calcium imaging assays

A G_α15gust44_-jGCaMP7s stable cell line was generated using the Flp-In™ system (Invitrogen, R75007 and K601002) according to the manufacturer’s instructions. G_α15/gust44_ ^39^ is a modified Gα15 with the last 44 amino acids replaced with the corresponding sequence from GNAT3. jGCaMP7s is a genetically encoded calcium indicator ^40^ (Addgene,104463).

G_α15gust44_-jGCaMP7s cells were seeded in poly-lysine treated 96-well clear bottom plates at a density of ∼3.5 ×10^4^ cells/well and cultured in low glucose DMEM (Life Technologies, 11885076) supplemented with 10% FBS (Life Technologies, A5669502) at 37 °C with 5% CO_2_. At 50-70% confluency, the cells were transduced with baculovirus (12 µL per well) carrying wild-type TAS1R2+3, mutant TAS1R2+3 or empty vector.

Cells were assayed 48 h post-transduction. After two washes with DPBS (Gibco, 14040216), the cells were loaded with 50 µL assay buffer (DPBS supplemented with 1 mM sodium pyruvate and 20 mM HEPES, pH 7.5). Fluorescence changes in response to tastant stimulation were measured using a CLARIOstar Plus microplate reader (BMG Labtech) at 0.5 s intervals over 60 s, with excitation at 470 nm and emission at 515 nm. Stimulus (50 µL) was added to each well at 10 s.

Raw fluorescence signals were smoothed using a 3-point moving average and normalized as ΔF/F_0_, where F_0_ is the mean signal from 5–10 s and ΔF is the raw signal minus F_0_. At each tested concentration, the response to stimulation was quantified as the area under the curve (AUC) of ΔF/F_0_ from 30–50 s, with the corresponding empty vector control response subtracted. The EC_50_ values were determined by four-parameter nonlinear regression using GraphPad Prism.

### SDS-PAGE

SDS-PAGE analysis was performed as previously described ^1^. Briefly, 5 µL of each purified protein sample was mixed with Laemmli loading buffer and DTT and loaded onto precast 4–15% Mini-PROTEAN TGX Stain-Free Protein Gels (Bio-Rad, 4568083) for separation. Gels were stained with Coomassie blue to visualize protein bands and imaged using a Gel Doc XR+ Gel documentation system (Bio-Rad).

### QUANTIFICATION AND STATISTICAL ANALYSIS

The statistical analysis of cryo-EM density maps and models was performed by CryoSPARC ^43^ and Phenix ^46^. The 0.143 Fourier Shell Correlation (FSC) criterion was used to estimate resolution of cryo-EM density maps. The DAQ values were generated by Kihara lab’s EMSuite Server ^41^. The RMSD values were calculated by the rmsd function in ChimeraX. The statistical analysis for cell-based assays was carried out using custom MATLAB scripts and GraphPad Prism 10. Data are presented as mean ± SEM. Details of statistical tests used are indicated in the respective figure legends and methods section.

Thaumatin-receptor binding interface areas were calculated using PDBePISA ^47^ web server (https://www.ebi.ac.uk/pdbe/pisa/) with default settings.

Binding pocket cavity analysis was performed using FPocketWeb, a web server adaptation of Fpocket ^48^, which is used for the identification and annotation of cavities in protein structures. Analysis was performed using the highest resolution neotame-bound VFT and the previously published sucralose-bound VFT (PDB: 9NOV). For both models, the top hit identified the ligand binding pocket.

## ACKNOWLEDGEMENTS

We thank Professors Chi-Min (Mimi) Ho and Larry Shapiro for their flexibility with Krios scheduling time. We thank Tanya Tabachnik for her continued support to the Zuckerman Institute Krios facility and Chi Wang for help in managing the Krios and image collection. We thank members of the Zuker lab for valuable comments and suggestions, and Laura Rickman for expert help with figures. A.N.C. was supported by a Medical Scientist Training Program grant from the National Institute of General Medical Sciences of the National Institutes of Health under award number: T32GM152349 to the Weill Cornell/Rockefeller/Sloan Kettering Tri-Institutional MD-PhD Program. C.S.Z. is an investigator of the Howard Hughes Medical Institute. This article is subject to HHMI’s open access to publications policy. HHMI laboratory heads have previously granted a non-exclusive CC BY 4.0 license to the public and a sublicensable license to HHMI in their research articles. Pursuant to those licenses, the author-accepted manuscript of this article can be made freely available under a CC BY 4.0 license immediately upon publication.

## AUTHOR CONTRIBUTIONS

The work described in this study was carried out, from beginning to end, by Z.L. and Z.J., together, they designed the study, carried out the experiments, collected and analyzed cryo-EM data, and generated structure density maps and models. J.K. generated mutant receptors, performed cell-based assays, designed experiments, and analyzed data. A.N.C. analyzed data and generated density maps and models. A.W.P.F. analyzed data, generated density maps and models, and provided continued guidance in all aspects of cryo-EM. C.S.Z. designed the study, analyzed data, and supervised the entire project. C.S.Z., Z.J., and Z.L. wrote the paper; all authors contributed to the manuscript.

## RESOURCE AVAILABILITY

### Lead contact

Further information and requests for resources and reagents should be directed to the lead contact, Charles Zuker.

### Materials availability

Constructs generated for receptor expression are available upon request.

## SUPPLEMENTAL INFORMATION

**Figure S1.**
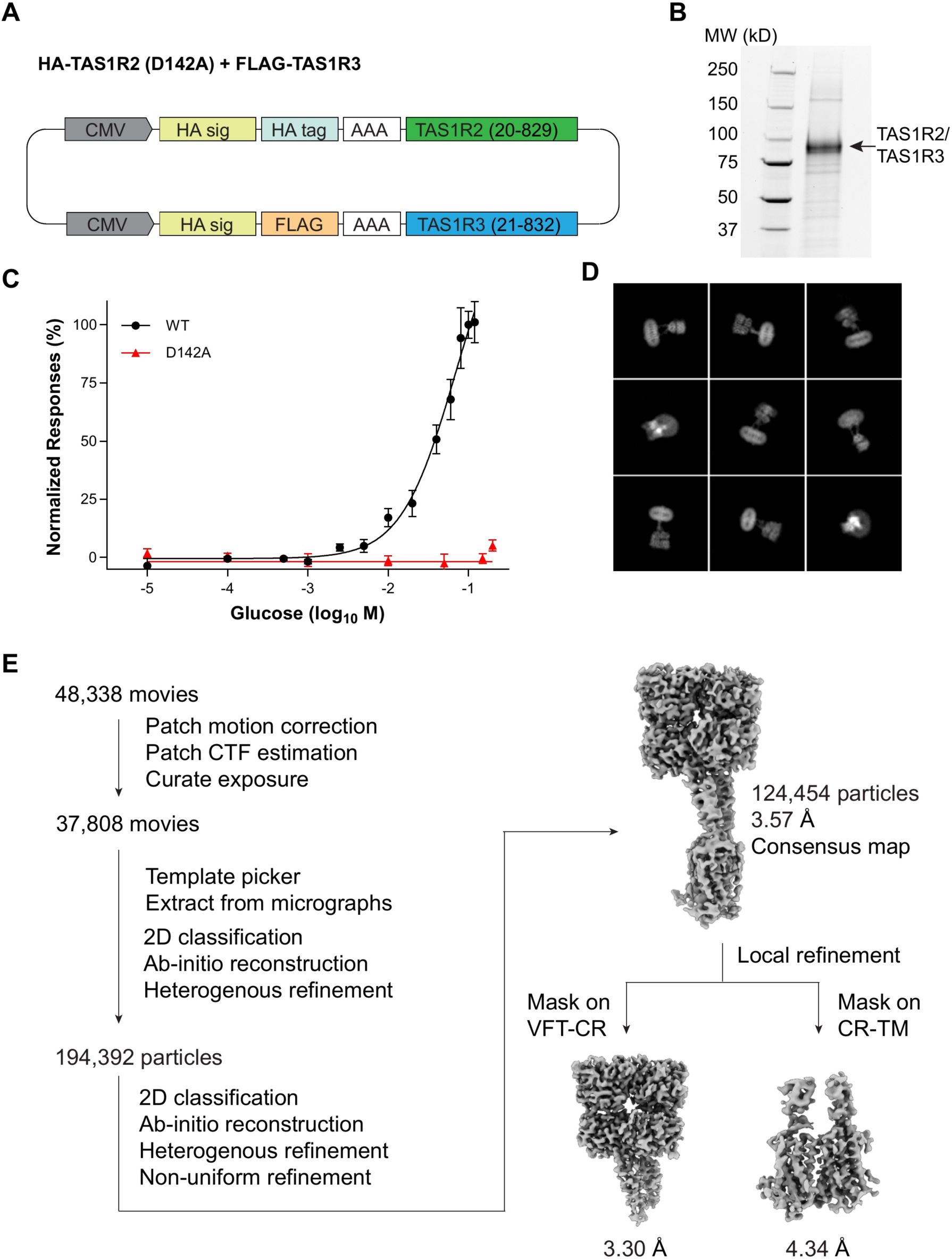
Structure determination of the apo human sweet receptor, related to Figure 1. (A) Schematic of the dual-expression construct encoding HA-TAS1R2(D142A) and FLAG-TAS1R3 ^1^; the two subunits are driven by separate CMV promoters arranged in opposite orientations. CMV, human cytomegalovirus immediate-early promoter and enhancer; HAsig, the influenza hemagglutinin signal peptide (MKTIIALSYIFCLVFA); AAA, a three-alanine linker; HA tag, the influenza HA epitope (YPYDVPDYA); FLAG tag, DYKDDDDK. The numbers give the TAS1R2 (residues 20–829) and TAS1R3 (residues 21–832) segments present in each construct. (B) SDS-PAGE of the purified apo receptor; the band corresponding to TAS1R2/TAS1R3 (∼100 kDa) is indicated. (C) Glucose dose responses of the wild-type (WT, black) and TAS1R2-D142A mutant (red) sweet receptor, measured by cell-based calcium imaging. Flp-In 293 cells (Invitrogen, R75007) stably expressing Gα15gust44^39^ and jGCaMP7s^40^ were transduced with baculoviruses encoding WT or mutant TAS1R2+3 (see STAR Methods). Signals were background-subtracted using cells transduced with empty vector. Since D142 is required for agonist binding, the D142A substitution abolishes the glucose response and thereby traps the receptor in its ligand-free (apo) state. Data are mean ± SEM; n = 8– 9 independent replicates. (D) Representative 2D class averages of the apo sweet receptor. (E) Workflow used to process the cryo-EM data for the apo sweet receptor. After motion correction, CTF estimation, and exposure curation, a consensus map was obtained; the VFT-CR and CR-TM portions of the receptor were then locally refined separately and merged into a composite map (see STAR Methods).

**Figure S2.**
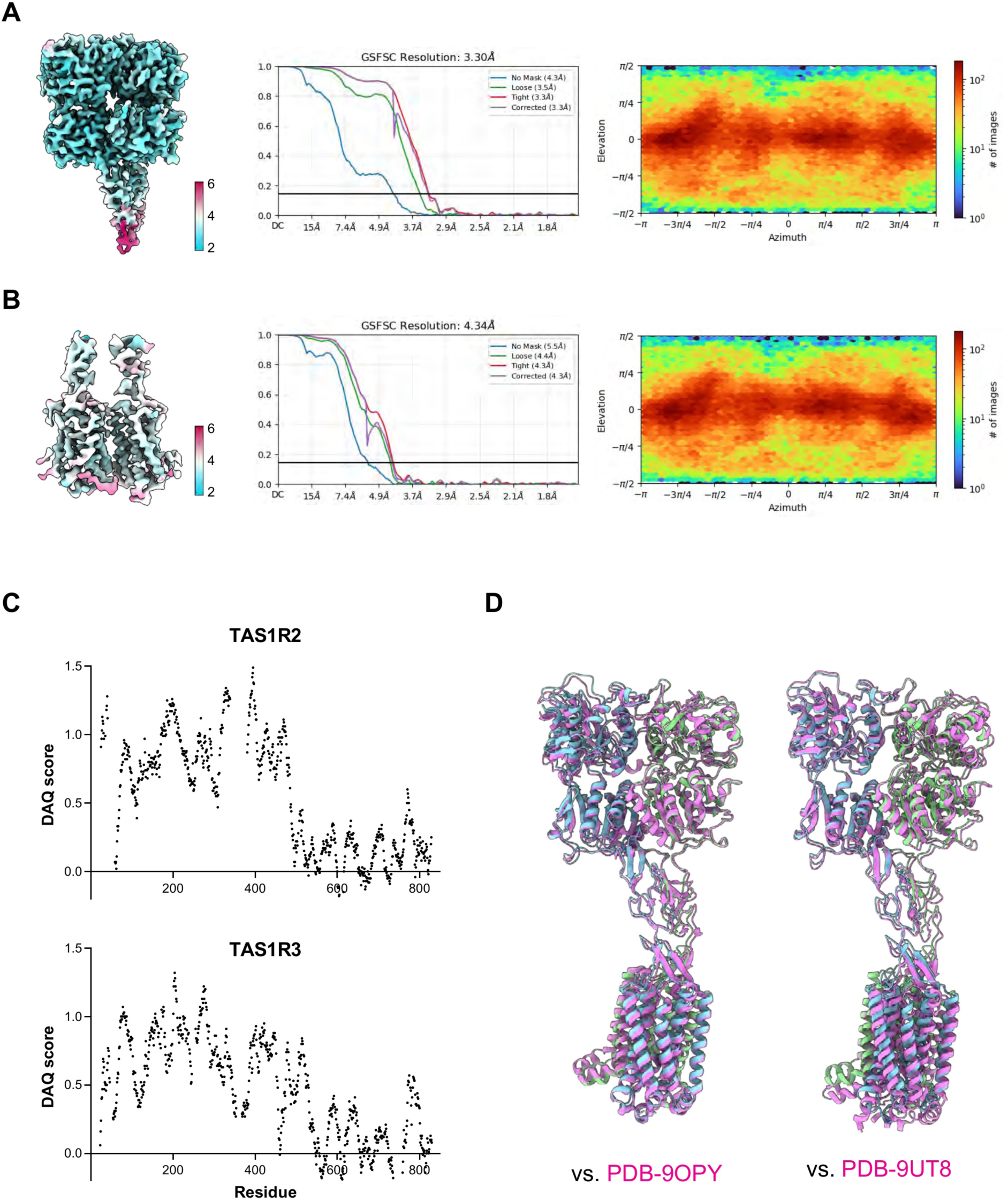
Structural analysis of the apo sweet receptor, related to Figures 1 **and 2**. (A and B) Validation of the locally refined maps that cover the VFT-CR region (A) and the CR-TM region (B) of the apo TAS1R2(D142A)+TAS1R3 receptor. For each map, the panels present (from left to right) the local resolution map, the gold-standard Fourier shell correlation (GSFSC) curve, and the particle orientation (Euler angle) distribution, all computed in cryoSPARC. The two locally refined maps were combined to build the composite map in Figure S3. (C) Per-residue DAQ (amino acid-wise model quality) scores ^41^ for the apo TAS1R2(D142A) (top) and TAS1R3 (bottom) models. (D) Overlay of the apo TAS1R2(D142A) (green) and TAS1R3 (blue) model onto previously reported apo structures (magenta; PDB: 9OPY and 9UT8); Cα RMSD = 2.16 Å for 9OPY and 3.22 Å for 9UT8.

**Figure S3.**
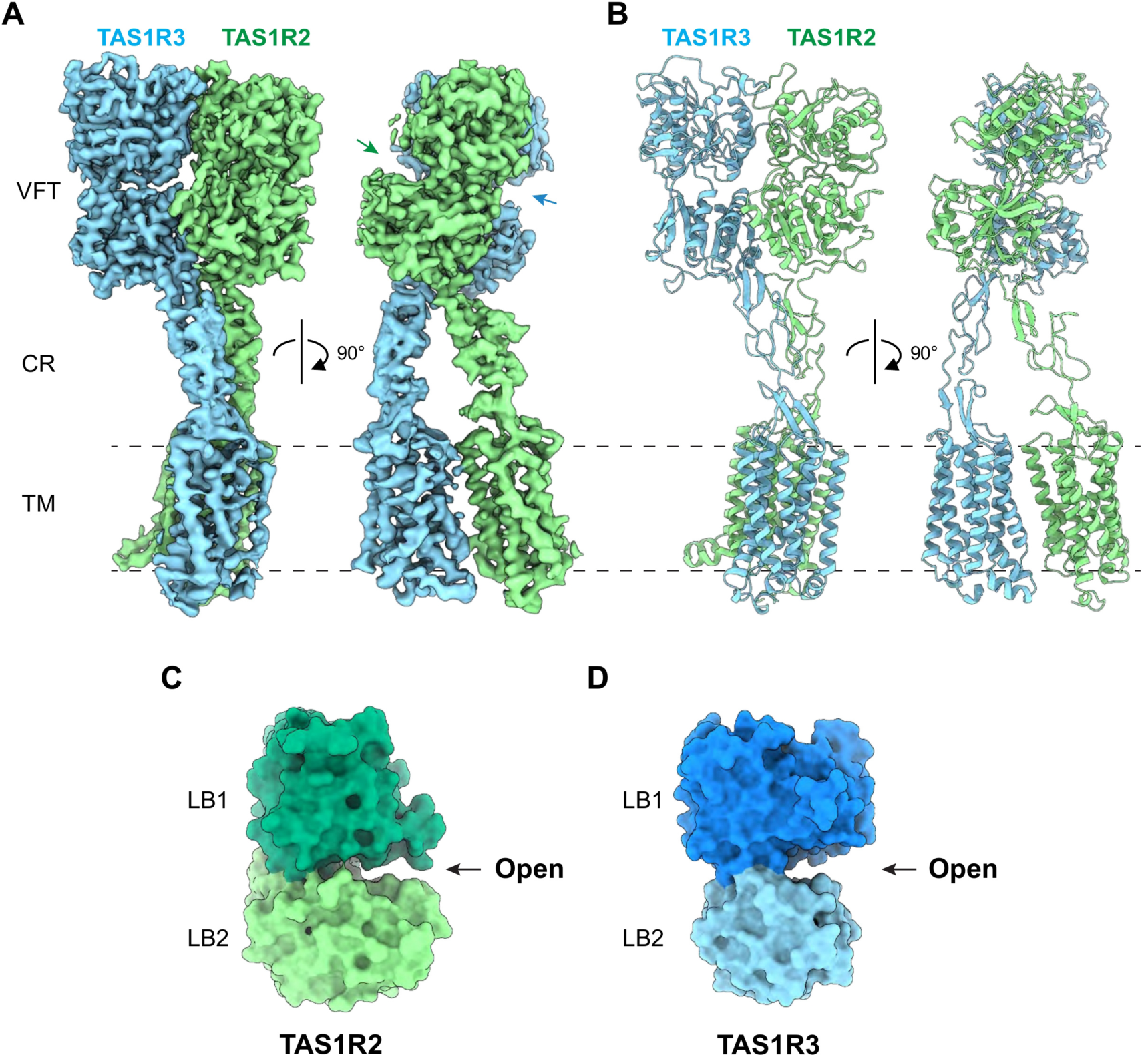
Structure of the apo human sweet receptor, related to Figures 1 **and 2**. (A and B) Cryo-EM composite map (A) and atomic model (B) of the apo, heterodimeric TAS1R2+3 sweet receptor (TAS1R2, green; TAS1R3, blue), displayed in two orientations that differ by a 90° clockwise rotation. Refinement and validation statistics for the model in (B) are listed in Table S1. VFT, Venus flytrap domain; CR, cysteine-rich domain; TM, transmembrane domain. Arrows mark the open clefts between the upper and lower lobes of each VFT; the dashed lines mark the boundaries of the lipid bilayer. (C and D) Surface (space-filling) representations of the TAS1R2-VFT (C) and TAS1R3-VFT (D) in the apo state. Each VFT is built from two lobes, LB1 and LB2; in the apo receptor both subunits are open.

**Figure S4.**
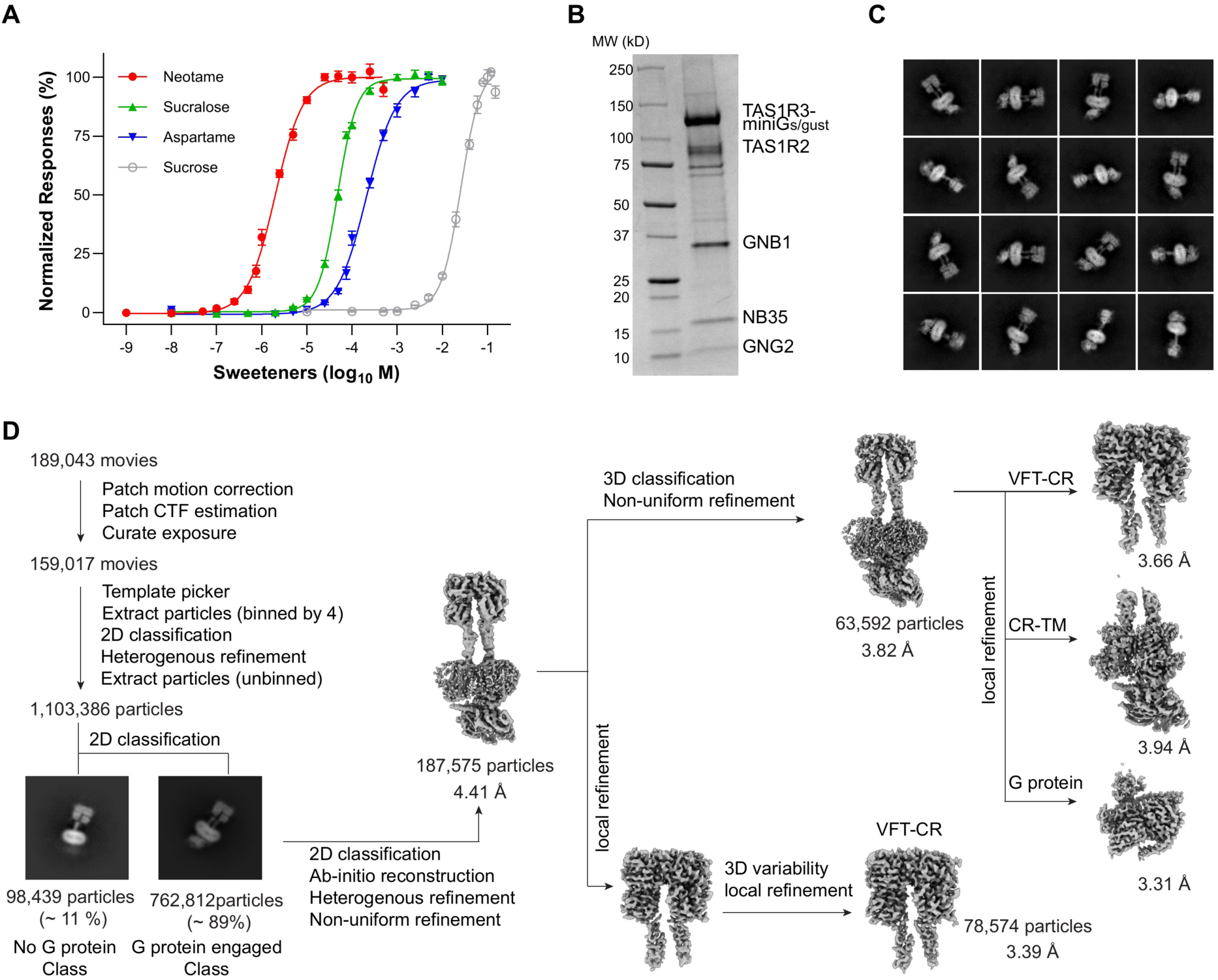
Structure determination of the neotame- and G protein-bound human sweet receptor, related to Figures 1 **and 2**. (A) Dose responses of the sweet receptor to neotame, sucralose, aspartame, and sucrose, measured by cell-based calcium imaging. The measured EC_50_ values are 2.09 ± 0.19 μM (neotame), 44.65 ± 4.01 μM (sucralose), 229.4 ± 18.2 μM (aspartame), and 19.27 ± 3.78 mM (sucrose). (B) SDS-PAGE of the purified complex, confirming the presence of TAS1R2, TAS1R3-miniGs/gust, GNB1, Nb35, and GNG2. (C) Representative 2D class averages of the neotame- and G protein-bound sweet receptor. (D) Workflow used to process the cryo-EM data for the neotame- and G protein-bound sweet receptor. After 3D classification and non-uniform refinement, the VFT-CR, CR-TM, and G protein regions were each locally refined (see STAR Methods).

**Figure S5.**
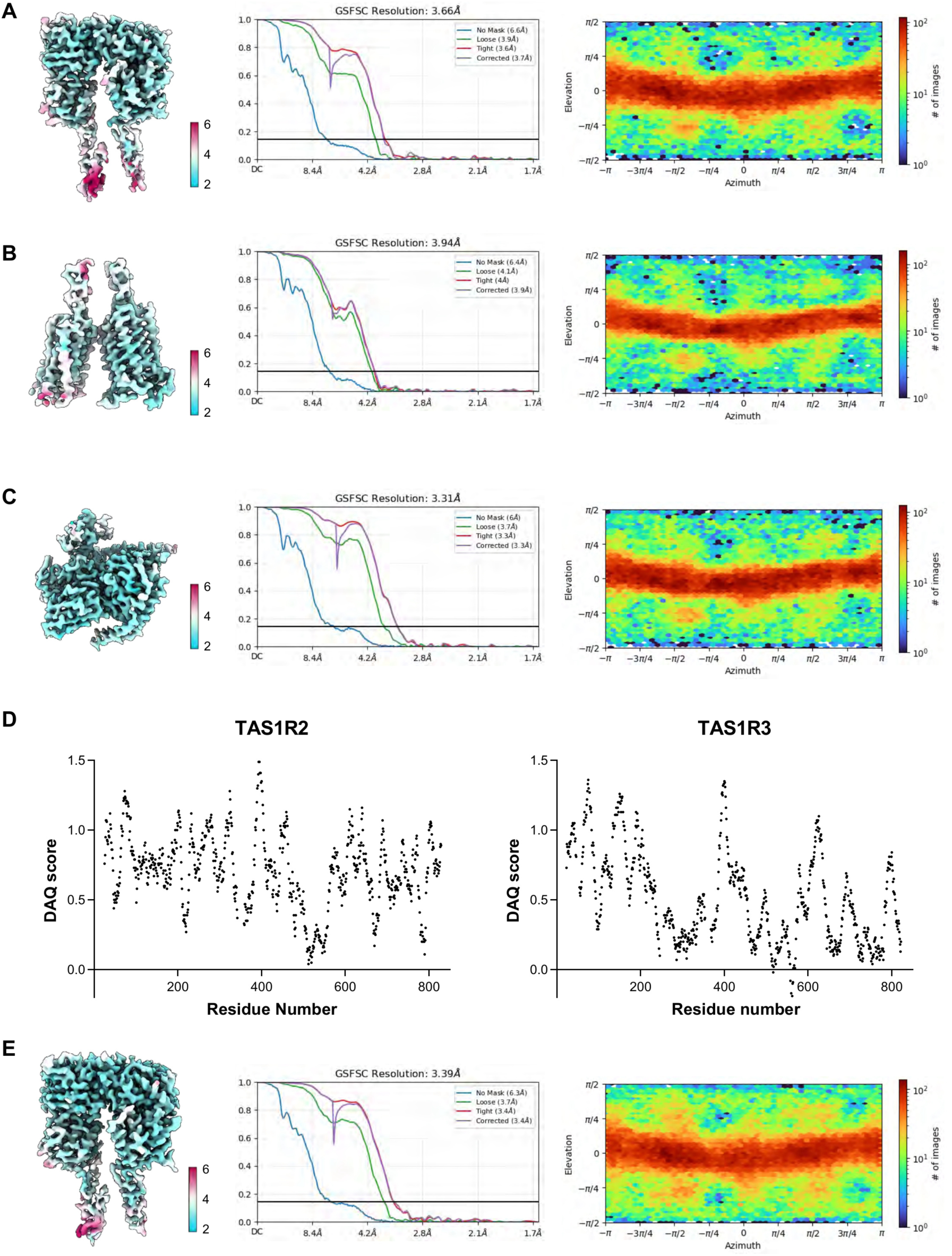
Cryo-EM map and model validation of the neotame- and G protein-bound human sweet receptor, related to Figures 1 **and 2**. (A) Validation of the locally refined map covering the VFT and the upper portion of the TAS1R2+3 CR linker. The panels show (left to right) the local resolution map, the gold-standard Fourier shell correlation (GSFSC) curve, and the particle orientation (Euler angle) distribution, computed in cryoSPARC. (B) Validation of the locally refined map covering the lower portion of the CR linker together with the TM domains. (C) Validation of the locally refined map covering the G protein complex. The three locally refined maps in (A)–(C) were combined to build the composite map in Figure 1. (D) Per-residue DAQ scores^41^ for TAS1R2 (left) and TAS1R3 (right). (E) Validation of the locally refined VFT-CR map.

**Figure S6.**
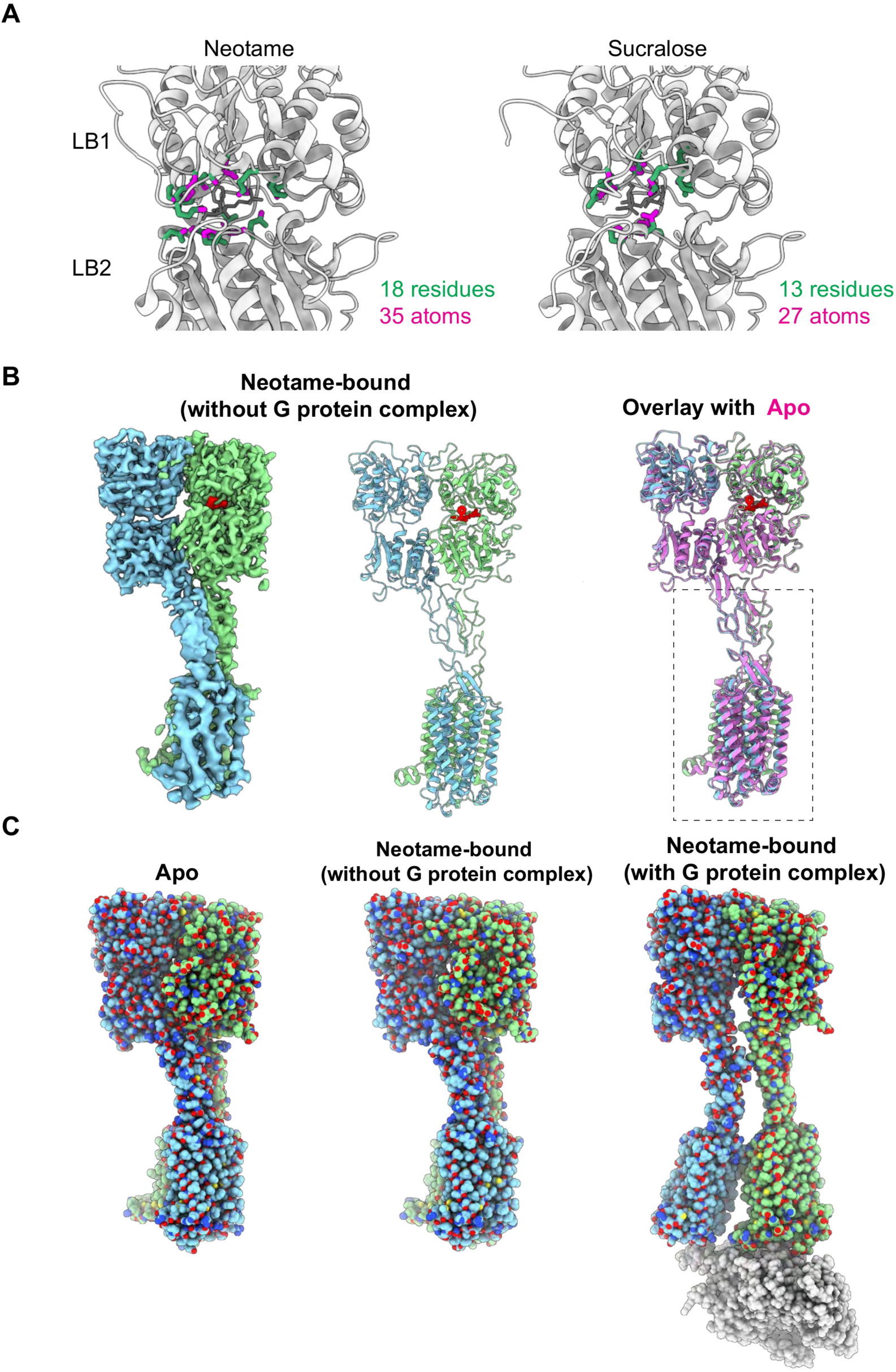
Analysis of ligand binding and structural changes, related to Figures 1 **and 2**. (A) Binding pockets for neotame (left) and sucralose (right), drawn on a gray ribbon model. Atoms lying within 4 Å of the ligand are colored magenta; residues are colored green. Neotame is contacted by 18 residues (Ser40, Ala43, Met45, Lys65, Ile67, Tyr103, Asp142, Asn143, Ser144, Glu145, Ser165, Ile167, Asp213, Tyr215, Pro277, Glu302, Ser303, and Val384), and sucralose is contacted by 13 residues (Ser40, Lys65, Ile67, Leu71, Tyr103, Asp142, Asn143, Ser165, Pro277, Asp278, Glu302, Ser303, and Val384). (B) Cryo-EM map (left) and atomic model (middle) of the neotame-bound TAS1R2+3 receptor (without the G protein complex); neotame in red. Superposing this model on the apo structure (right) reveals the similarity in their CR-TM domains (RMSD = 3.8 Å for all atoms and 0.9 Å for Cα); the dashed box marks the CR and TM region. (C) Space-filling models of the apo, neotame-bound, and neotame- and G protein-bound receptor, highlighting the conformational differences that accompany ligand binding and G protein coupling.

**Figure S7.**
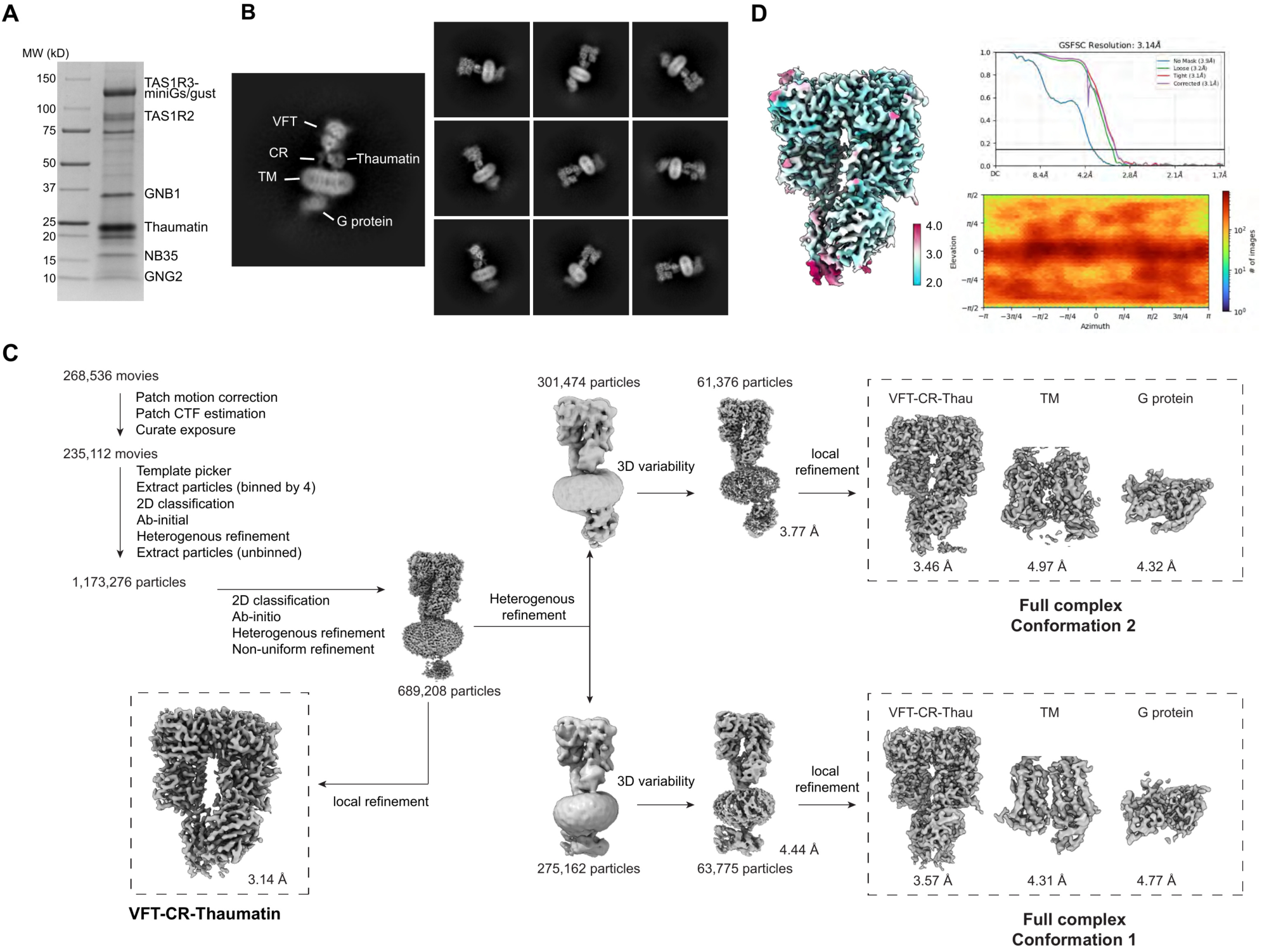
Structure determination of the thaumatin- and G protein-bound human sweet receptor, related to Figure 3. (A) SDS-PAGE of the purified complex, confirming the presence of TAS1R2, TAS1R3-miniGs/gust, GNB1, Nb35, GNG2, and thaumatin. (B) Representative 2D class averages of the thaumatin- and G protein-bound sweet receptor. Left panel is annotated to mark the VFT, CR, TM domains, the bound thaumatin, and the G protein complex. (C) Workflow used to process the cryo-EM data for the thaumatin- and G protein-bound sweet receptor. Heterogeneous refinement resolved two distinct conformations (conformations 1 and 2); for each, the VFT-CR-thaumatin, TM, and G protein regions were locally refined (see STAR Methods). (D) Validation of the locally refined map covering the VFT, the CR linker, and the bound thaumatin. The panels show the local resolution map (left), the gold-standard Fourier shell correlation (GSFSC) curve (top right), and the particle orientation (Euler angle) distribution (bottom right), computed in cryoSPARC.

**Figure S8.**
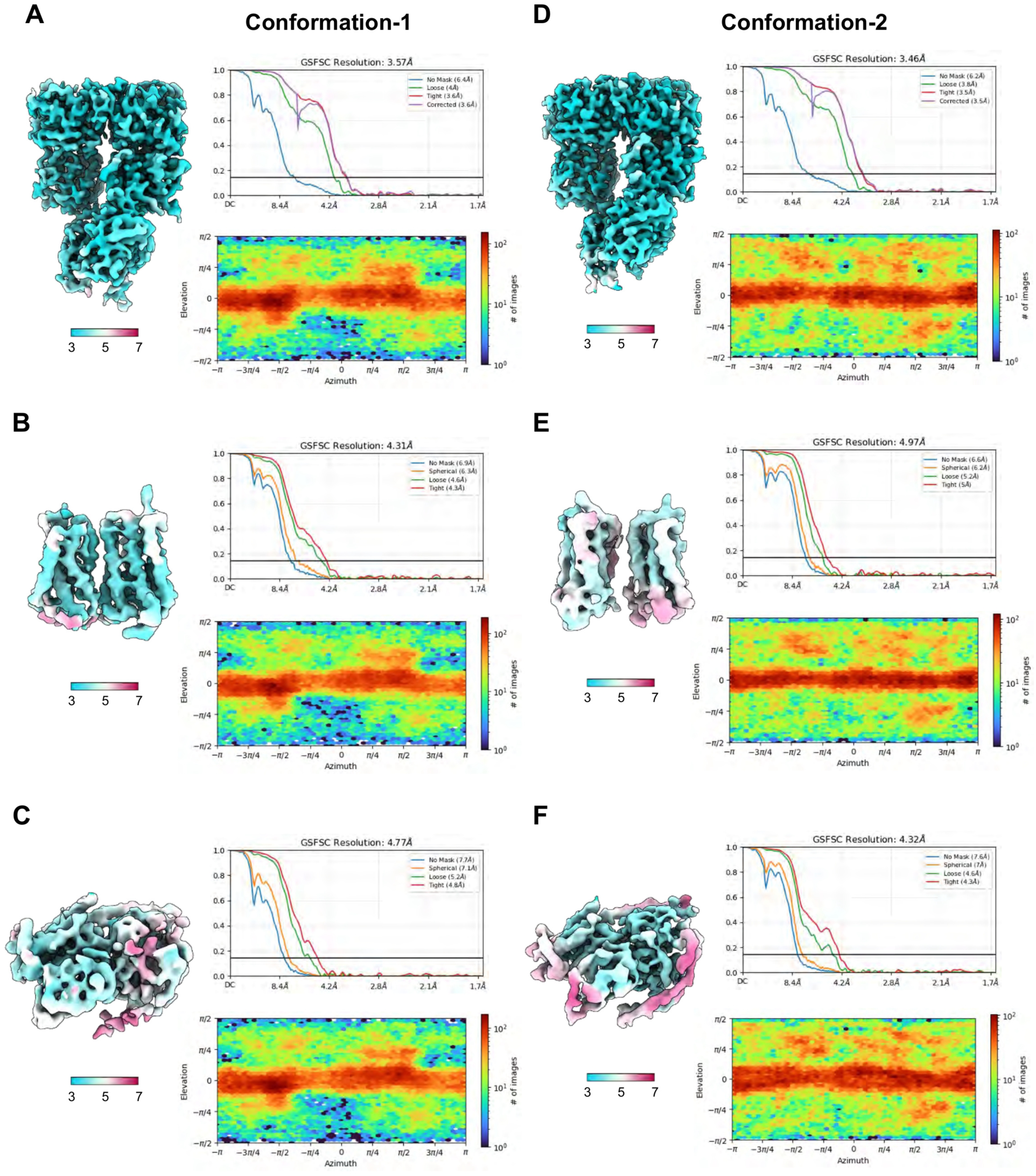
Cryo-EM map and model validation of the thaumatin- and G protein-bound human sweet receptor, related to Figure 3. Panels (A)–(C) correspond to conformation 1 and (D)–(F) to conformation 2. In every panel the local resolution map is at left, the gold-standard Fourier shell correlation (GSFSC) curve at top right, and the particle orientation (Euler angle) distribution at bottom right, all computed in cryoSPARC. (A and D) Validation of the locally refined map covering the VFT, the CR linker, and the thaumatin. (B and E) Validation of the locally refined map covering the TM domains of the TAS1R2+3 receptor. (C and F) Validation of the locally refined map covering the G protein complex. The maps in (A)–(C) were combined to build the composite map for conformation 1 (Figure 3A), and those in (D)–(F) the composite map for conformation 2 (Figure 3B).

**Figure S9.**
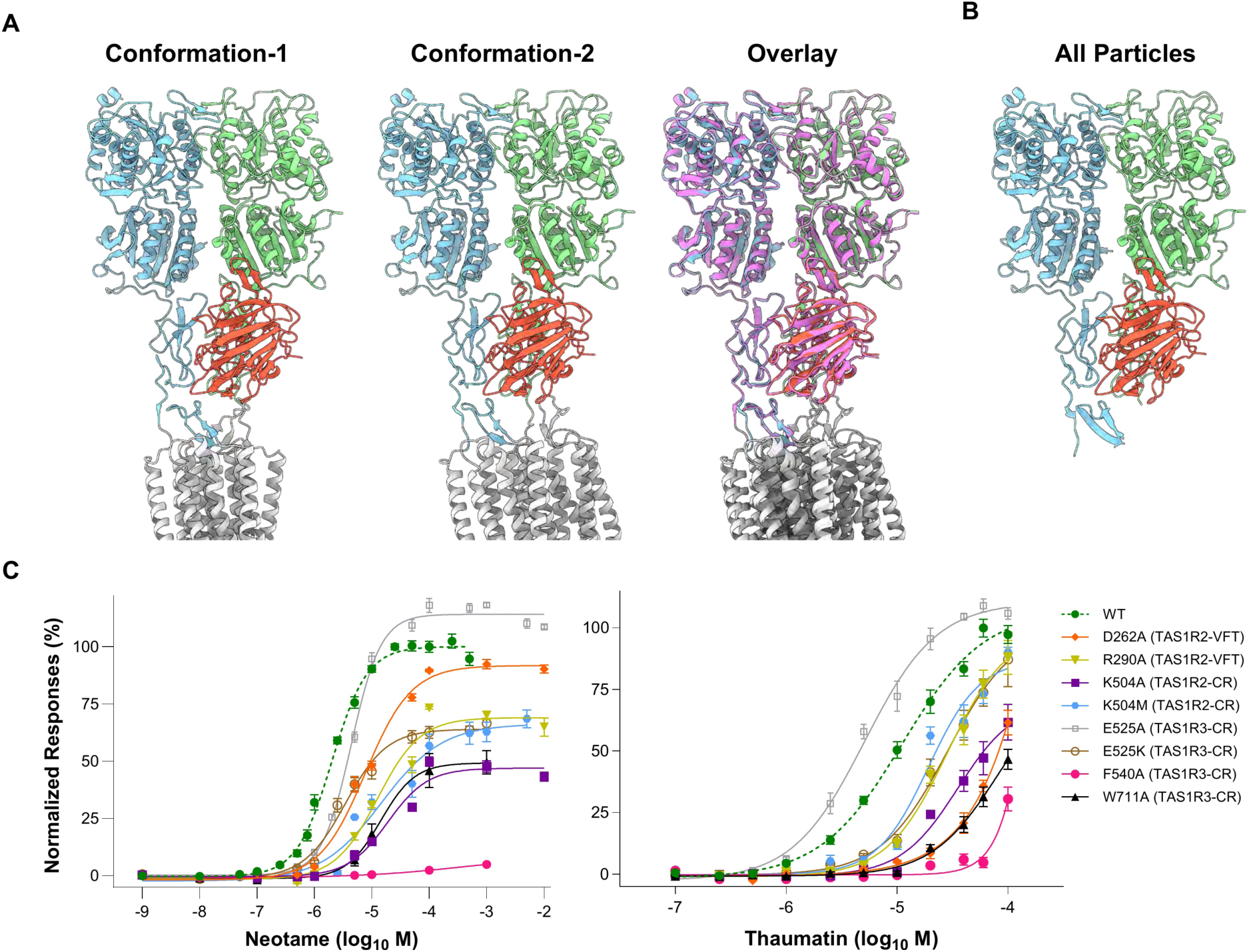
Comparison of the two conformations of the thaumatin-bound human sweet receptor, related to Figure 3. (A) The receptor is shown in conformation 1 (left), conformation 2 (middle), and as an overlay of the two (right). The overlay shows the close similarity of the thaumatin-bound extracellular domain (ECD) between the two conformations (RMSD = 1.27 Å for all atoms and 0.59 Å for Cα). (B) Atomic model of the thaumatin-bound ECD built from particles pooled across both conformations (see Figure S7). (C) Eight different point mutants, spanning six residues of the receptor-thaumatin interface, were assayed using cell-based assays (TAS1R2-VFT: D262A, R290A; TAS1R2-CR: K504A, K504M; TAS1R3-CR: E525A, E525K, F540A, W711A; see Figure 5). Data are mean ± SEM; at least 4 independent replicates. The WT responses to neotame are shared with Figure S4A and the WT responses to thaumatin are shared with Figure 4D.

**Figure S10.**
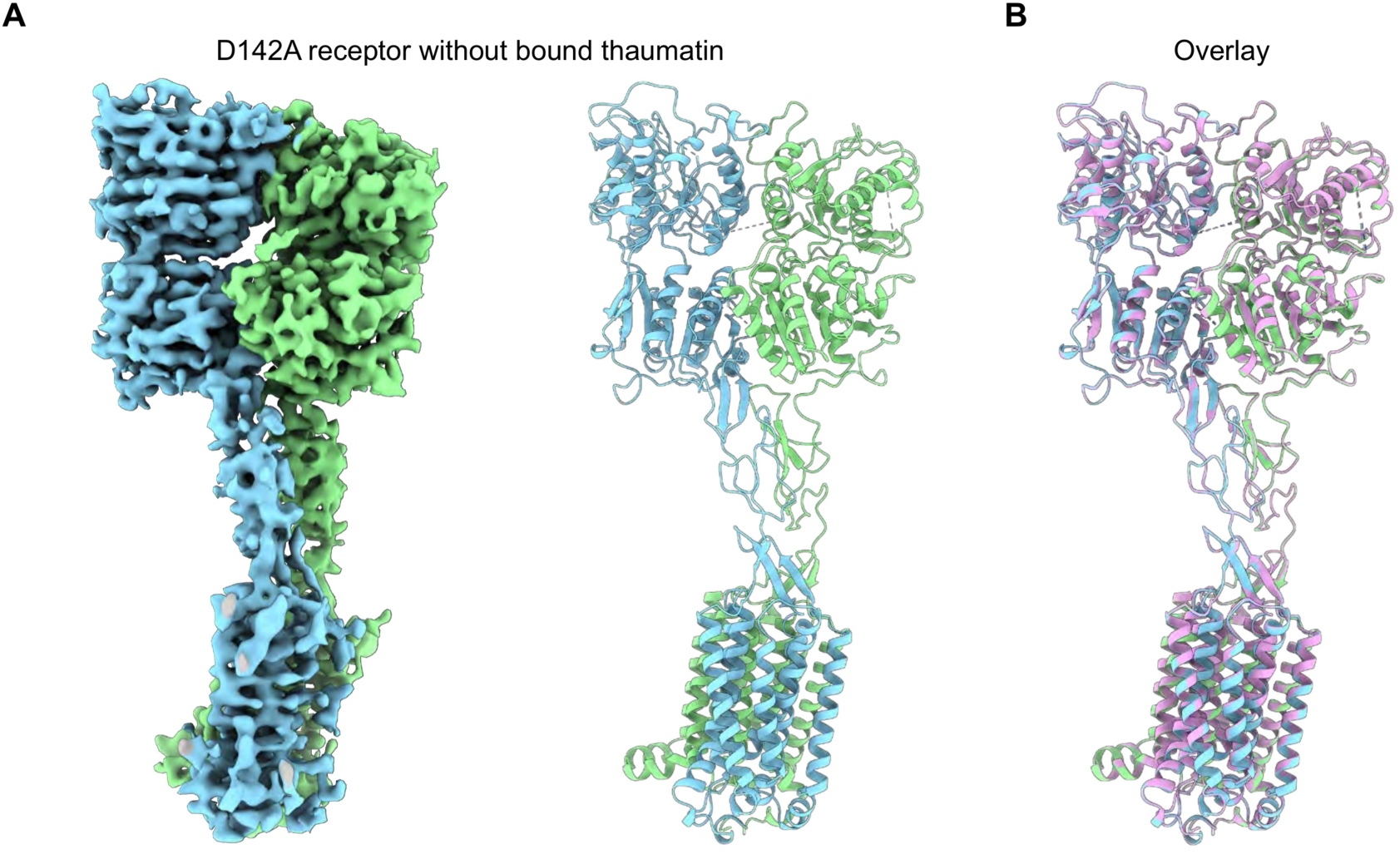
Structure of the TAS1R2(D142A)+TAS1R3 receptor in the absence of bound thaumatin, related to Figure 4. (A) Cryo-EM map (left) and atomic model (right) of the TAS1R2(D142A)+TAS1R3 receptor purified from studies in the present of thaumatin; no particles with thaumatin-bound receptor(D142A) were recovered. TAS1R2, green; TAS1R3, blue. (B) Superposition with the apo(D142A) sweet receptor structure (See figure S3); RMSD = 0.858 Å for all atoms.

**Figure S11.**
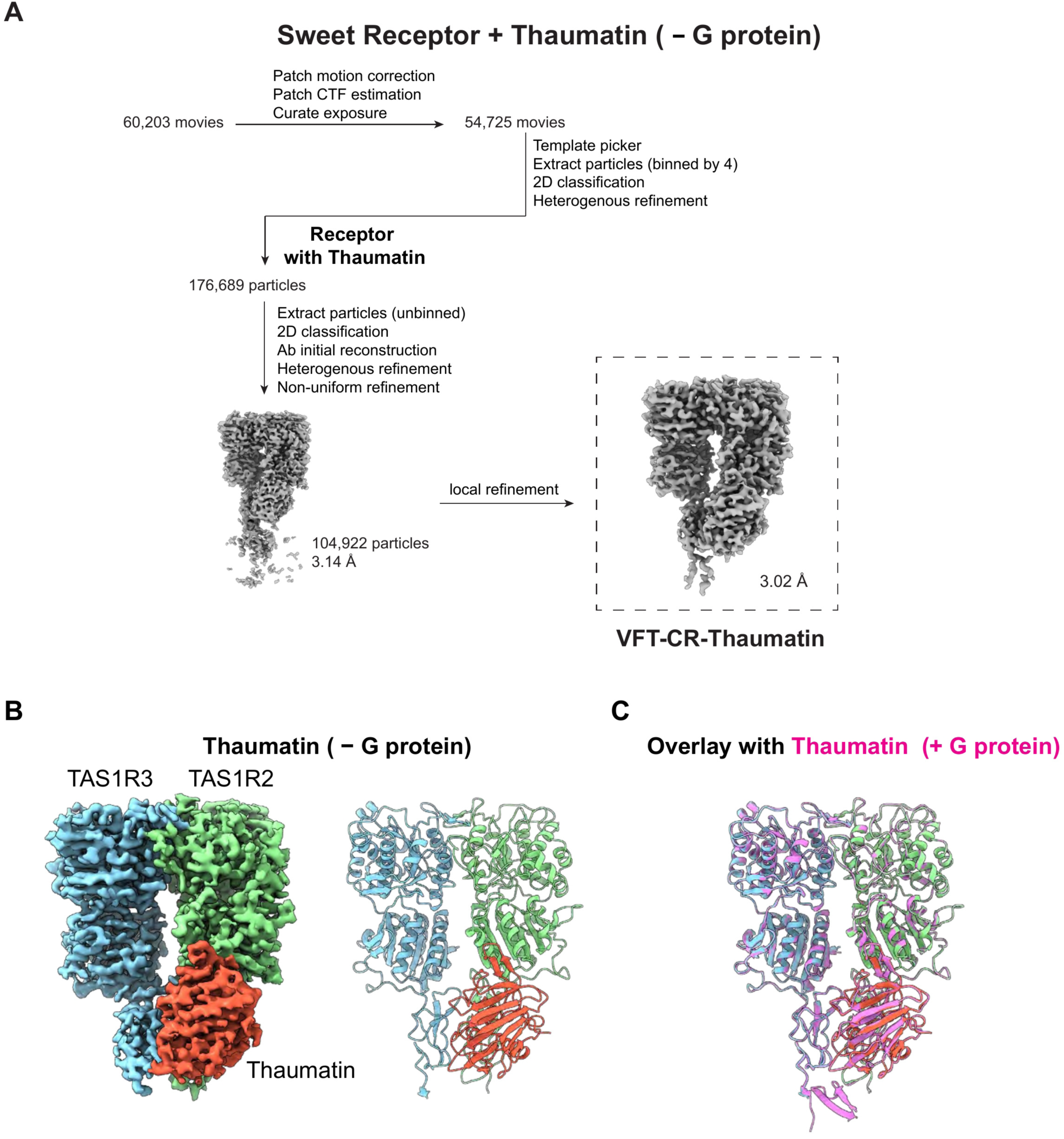
Structure determination of the thaumatin-bound (no G protein) human sweet receptor, related to Figure 7. (A) Workflow used to process the cryo-EM data for the thaumatin-bound sweet receptor purified without the G protein; local refinement of the VFT-CR-thaumatin region produced the final map (see STAR Methods). (B) Cryo-EM map (left) and atomic model (right) of the thaumatin-bound receptor (TAS1R2, green; TAS1R3, blue; thaumatin, red). (C) Superposition of the thaumatin-bound structures solved with and without the G protein (magenta, with G protein), showing that the two are essentially identical (RMSD = 1.043 Å for all atoms and 0.426 Å for Cα).

**Figure S12.**
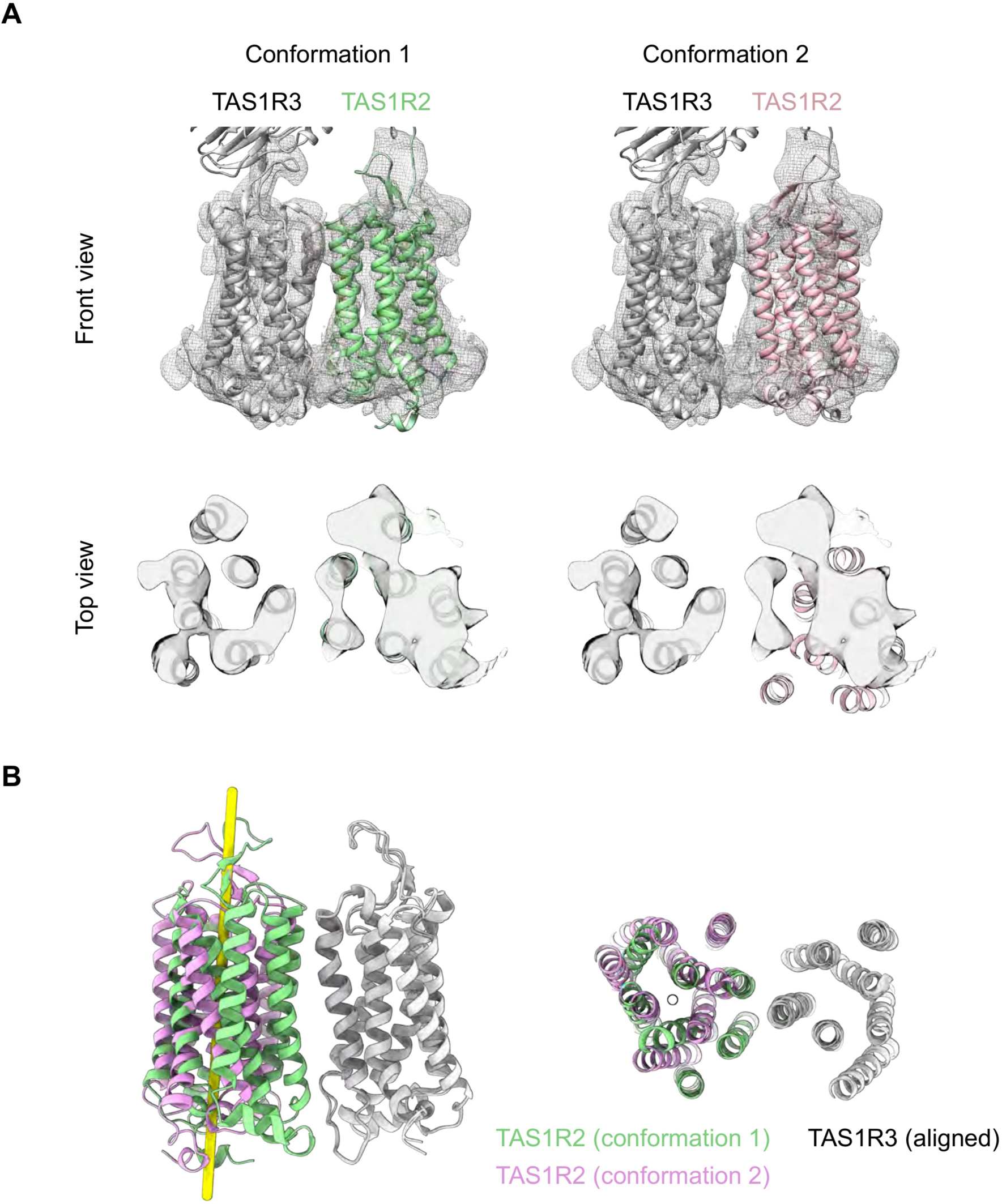
TM domain analysis of the thaumatin- and G protein-bound sweet receptor, related to Figure 7. (A) Rigid-body fit of the TM-domain models from the thaumatin- and G protein-bound receptor into the density map of the thaumatin-bound receptor solved without the G protein. Shown are Conformation 1 (TAS1R2-TM, green) and conformation 2 (TAS1R2-TM, pink). Top, side views; bottom, cross-sectional slices through the TM bundle. The density is consistent with the TM arrangement in conformation-1 but is a poor match to conformation 2. Separate masks around the TAS1R2-TM and TAS1R3-TM regions, and a lower contour level for TAS1R2-TM were used to better illustrate the density. (B) Comparison of the TM-domain models from conformation 1 and conformation 2. The models from the two conformations are aligned to TAS1R3-TMs shown in gray; TAS1R2-TM is green (conformation 1) and magenta (conformation 2). Left, side view; right, top view. The yellow rod (left) marks the axis about which TAS1R2-TM rotates as it moves from conformation 1 to conformation 2.

**Table S1.** Cryo-EM data collection, refinement and validation statistics, related to STAR Methods.

|  | Apo-D142A | Neotame + G protein | Neotame + G protein (VFT) | Neotame | Thaumatin + G protein (VFT-CR-Thau) | Thaumatin + G protein (conformation 1) | Thaumatin + G protein (conformation 2) |
|---|---|---|---|---|---|---|---|
| **Data Collection and processing** |  |  |  |  |  |  |  |
| Magnification | 105,000 | 105,000 | 105,000 | 105,000 | 105,000 | 105,000 | 105,000 |
| Voltage (kV) | 300 | 300 | 300 | 300 | 300 | 300 | 300 |
| Electron exposure (e<sup>–</sup>/Å<sup>2</sup>) | 59.06 | 59.06 | 59.06 | 59.06 | 59.06 | 59.06 | 59.06 |
| Defocus range (µm) | -1.2 to -2.0 | -1.2 to -2.0 | -1.2 to -2.0 | -1.2 to -2.0 | -1.2 to -2.0 | -1.2 to -2.0 | -1.2 to -2.0 |
| Pixel size (Å) | 0.823 | 0.823 | 0.823 | 0.823 | 0.823 | 0.823 | 0.823 |
| Symmetry imposed | C1 | C1 | C1 | C1 | C1 | C1 | C1 |
| FSC threshold | 0.143 | 0.143 | 0.143 | 0.143 | 0.143 | 0.143 | 0.143 |
| Final particle number | 124,454 | 63,592 | 78,574 | 190,972 | 689,208 | 63,775 | 61,376 |
| Map resolution (Å) | 3.30 (VFT-CR)<br>4.34 (CR-TM) | 3.66 (VFT-CR)<br>3.94 (CR-TM)<br>3.31 (G protein) | 3.39 | 3.62 (VFT-CR)<br>4.75 (CR-TM) | 3.14 | 3.57(VFT-CR-Thau)<br>4.31 (TM)<br>4.77 (G protein) | 3.46(VFT-CR-Thau)<br>4.97 (TM)<br>4.32 (G protein) |
| Map sharpening B factor (Å<sup>2</sup>) | 88.8 (VFT-CR)<br>188.8 (TMD-CR) | 87.0 (VFT-CR)<br>97.4 (CR-TM)<br>86.4 (G protein) | 77.2 | 118.0 (VFT-CR)<br>285.5 (CR-TM) | 94.5 | 96.3(VFT-CR-Thau)<br>149.6 (TM)<br>231.3 (G protein) | 92.1(VFT-CR-Thau)<br>329.7 (TM)<br>171.3 (G protein) |
| **Refinement** |  |  |  |  |  |  |  |
| Map model CC | 0.48 | 0.78 | 0.85 | 0.77 | 0.86 | 0.77 | 0.60 |
| Model composition |  |  |  |  |  |  |  |
| Non-hydrogen atoms | 12237 | 18482 | 7686 | 12555 | 9898 | 20005 | 20005 |
| Protein residues | 1527 | 2320 | 941 | 1565 | 1231 | 2526 | 2526 |
| Ligand | 0 | 1 | 1 | 1 | 0 | 0 | 0 |
| B factors (Å<sup>2</sup>) | 93.69 | 118.98 | 42.93 | 82.73 | 61.59 | 377.56 | 137.37 |
| R.m.s. deviations |  |  |  |  |  |  |  |
| Bond lengths (Å) | 0.003 | 0.003 | 0.003 | 0.003 | 0.006 | 0.003 | 0.003 |
| Bond angles (°) | 0.644 | 0.629 | 0.545 | 0.669 | 0.703 | 0.680 | 0.675 |
| Validation |  |  |  |  |  |  |  |
| MolProbity score | 1.58 | 1.74 | 1.50 | 1.96 | 2.08 | 1.92 | 1.84 |
| Clashscore | 7.06 | 9.6 | 9.42 | 16.37 | 10.12 | 14.70 | 11.42 |
| Poor rotamers (%) | 0.08 | 0.25 | 0.85 | 0.22 | 2.34 | 0.00 | 0.09 |
| Cβ deviations (%) | 0.00 | 0.00 | 0.00 | 0.00 | 0.00 | 0.00 | 0.00 |
| Ramachandran plot |  |  |  |  |  |  |  |
| Favored (%) | 96.83 | 96.43 | 98.16 | 96.32 | 95.97 | 96.36 | 96.12 |
| Allowed (%) | 3.17 | 3.57 | 1.84 | 3.68 | 4.03 | 3.64 | 3.88 |
| Outliers (%) | 0.00 | 0.00 | 0.00 | 0.00 | 0.00 | 0.00 | 0.00 |
| PDB | 37VZ | 37WB | 37WA | 37WD | 37WC | 37WE | 37WF |
| EMDB | EMD-78547 | EMD-78549 | EMD-78548 | EMD-78551 | EMD-78550 | EMD-78552 | EMD-78553 |
|  | Thaumatin (VFT-CR-Thau) | D142A without bound thaumatin | Thaumatin (TM, unsharpened) |  |  |  |  |
| **Data Collection and processing** |  |  |  |  |  |  |  |
| Magnification | 105,000 | 105,000 | 105,000 |  |  |  |  |
| Voltage (kV) | 300 | 300 | 300 |  |  |  |  |
| Electron exposure (e<sup>–</sup>/Å<sup>2</sup>) | 59.06 | 59.06 | 59.06 |  |  |  |  |
| Defocus range (µm) | -1.2 to -2.0 | -1.2 to -2.0 | -1.2 to -2.0 |  |  |  |  |
| Pixel size (Å) | 0.823 | 0.823 | 0.823 |  |  |  |  |
| Symmetry imposed | C1 | C1 | C1 |  |  |  |  |
| FSC threshold | 0.143 | 0.143 | 0.143 |  |  |  |  |
| Final particle number | 104,922 | 89,844 | 29,860 |  |  |  |  |
| Map resolution (Å) | 3.02 | 3.18 (VFT-CR)<br>4.17 (CR-TM) | 6.07 |  |  |  |  |
| Map sharpening B factor (Å<sup>2</sup>) | 63.6 | 70.7 (VFT-CR)<br>139.6 (CR-TM) | N/A |  |  |  |  |
| **Refinement** |  |  |  |  |  |  |  |
| Map model CC | 0.82 | 0.64 | N/A |  |  |  |  |
| Model composition |  |  |  |  |  |  |  |
| Non-hydrogen atoms | 9898 | 12237 | N/A |  |  |  |  |
| Protein residues | 1231 | 1527 | N/A |  |  |  |  |
| Ligand | 0 | 0 | N/A |  |  |  |  |
| B factors (Å<sup>2</sup>) | 81.33 | 36.37 | N/A |  |  |  |  |
| R.m.s. deviations |  |  |  |  |  |  |  |
| Bond lengths (Å) | 0.004 | 0.003 | N/A |  |  |  |  |
| Bond angles (°) | 0.615 | 0.645 | N/A |  |  |  |  |
| Validation |  |  |  |  |  |  |  |
| MolProbity score | 1.87 | 1.59 | N/A |  |  |  |  |
| Clashscore | 8.02 | 8.66 | N/A |  |  |  |  |
| Poor rotamers (%) | 2.15 | 0.00 | N/A |  |  |  |  |
| Cβ deviations (%) | 0.00 | 0.00 | N/A |  |  |  |  |
| Ramachandran plot |  |  |  |  |  |  |  |
| Favored (%) | 96.96 | 97.36 | N/A |  |  |  |  |
| Allowed (%) | 3.04 | 2.64 | N/A |  |  |  |  |
| Outliers (%) | 0.00 | 0.00 | N/A |  |  |  |  |
| PDB | 37WG | 37WH | N/A |  |  |  |  |
| EMDB | EMD-78554 | EMD-78555 | EMD-78546 |  |  |  |  |

